# How the measurement chain shapes estimates of brain dynamics

**DOI:** 10.64898/2026.12.16.774545

**Authors:** Sir-Lord Wiafe, Vince D. Calhoun

## Abstract

Measures of brain dynamics serve as markers of cortical hierarchy, aging, brain state, and disease. Yet they also reflect how activity is recorded and analyzed, which we describe as a measurement chain of three layers: an observation kernel, an additive background, and an analysis filter. We derive bounds on how far each layer pulls an estimate toward its own dynamics and when its contribution can be separated. Across three modalities, the measurement chain accounted for published intrinsic timescale effects and similarly shifted other dynamical readouts, yet test-retest reliability did not reveal it. In fMRI (1,441 people), filtering pulled timescales toward the filter’s own response, apparent age-related shortening tracked the white-noise background, and alignment with cortical hierarchy emerged only after separation. In EEG (608 adults), reported age and eyes-closed effects reflected the aperiodic background, alpha strength, and eye artifacts, whereas alpha itself decayed more slowly with eyes closed under every tested filter. In calcium imaging with ground-truth spikes (183 neurons), these distortions were confirmed, and our separation recovered spike timescales. We therefore provide methods to estimate the chain’s contributions and guidelines for reporting which findings survive separation.

## 1. INTRODUCTION

The brain is studied as a dynamical system^1^ whose reported dynamics describe how fast activity decays, at which frequencies it oscillates and how its modes evolve. In functional magnetic resonance imaging (fMRI), electroencephalography (EEG) and calcium imaging alike, they are read most often as the intrinsic timescale, how long activity takes to decay, and as spectral peaks or the eigenvalues of fitted operators^2–6^. Timescales have described a sensory-to-association hierarchy^2,3^, tracked development and aging^7,8^, separated states of consciousness^9^ and served as candidate disease markers^10^. Comparisons across scanners, laboratories and modalities assume such a measure means the same everywhere. All these applications assume, usually without testing it, that the dynamics read from a recording are the brain’s. Where it does not hold, differences between regions, people and groups can appear with no difference in the brain, and the numbers alone may not reveal it. In studying how the brain works, we would then partly be studying how we record it.

We model each recording as passing brain activity through a three-layer measurement chain. The first is an observation kernel, the transformation by which neural activity becomes the recorded signal, such as the fMRI hemodynamic response function (HRF), itself a brain process of neurovascular coupling, or the calcium indicator’s transient. The second is an additive background, everything recorded besides the process of interest, such as white measurement noise in fMRI, aperiodic 1/f activity in EEG and photon (shot) noise in calcium imaging. The third is the analyst’s filter. Each layer’s dynamics can enter the reported numbers. Parts of the chain’s influence have been noted, usually as a local nuisance in one modality. Measurement noise shortens fMRI autocorrelation^11^, aperiodic activity is conflated with rhythms in EEG^5^, and indicator kinetics and smoothing alter calcium statistics^12^. Previous fMRI studies reported opposite age effects in timescales under different filters^8,13^. Single sources of distortion have been studied within single modalities, but how the three layers jointly shape dynamical estimates, and when they can be separated from the brain’s, remains unclear.

Here we give such an account and test it. The observation kernel and filter are standardly modeled as linear time-invariant systems, for which three properties follow whether or not the brain itself is linear, although resting large-scale brain dynamics are well described by linear models^14^. First, an observation kernel or filter pulls reported dynamics toward its own, within a stated bound. Second, a background mixes in its own dynamics in proportion to its share of the variance. Third, that share is identifiable from the observation kernel’s stopband and separable without modeling the observation kernel, which remains in the estimate unless modeled. We test these predictions in three complementary modalities whose chains differ in their layers, namely resting-state fMRI (two large datasets), resting-state EEG (608 adults) and calcium imaging with simultaneously recorded ground-truth spikes. The spikes let us check both the distortions and their separation against the truth. We use the timescale as the probe because it is widely reported in all three^15^ and is read directly from the autocovariance, which for a linear system carries its dynamics^16^. The account extends to other readouts of that autocovariance, and in our data the chain also shifts fitted-operator decay times and spectral peaks and centroids.

Together, these give an account of how each layer shapes reported dynamics and which layers a recording can separate, exact for linear time-invariant chains. In three modalities, the chain accounted for published effects of filtering, age and brain state, and test–retest reliability did not reveal it. Where ground truth was available, separating the layers that can be separated recovered the spikes’ timescale, and reporting each measure beside its pipeline’s fixed point makes clear what an estimate still contains.

## 2. RESULTS

### 2.1 A recording returns the dynamics of the brain and its measurement chain together

Any dynamical measure of a recorded linear system, whether a timescale, a spectral peak or an operator eigenvalue, reflects the whole recording process. The brain process is convolved with the observation kernel, the background adds to it, and the analyst’s filter acts on both:

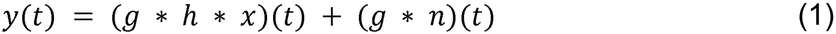

where *x*(*t*) is the brain process, *h* the observation kernel, *g* the analyst’s filter, *n*(*t*) the background and * convolution. Background means anything recorded besides the process whose dynamics are read (measurement noise, physiological interference or other neural activity). Without a model of *g* and *h*, any method recovers the dynamics of the cascade *g* * *h* * *x*, never of *x* alone (Fig. 1a).

**Fig. 1:**
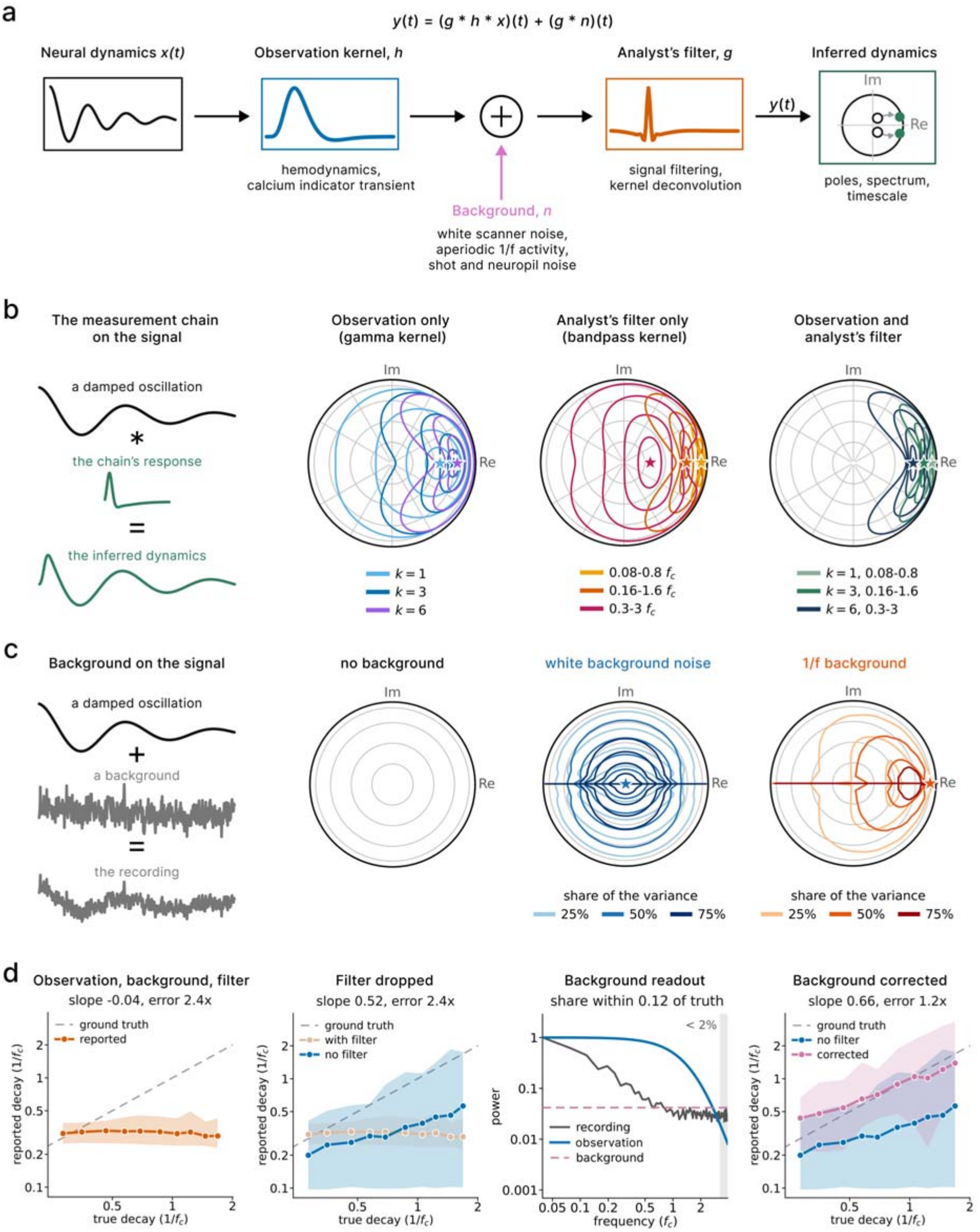
Kernels and backgrounds pull reported dynamics toward their own, and only the background’s pull can be undone. **(a)** The brain measurement chain. A brain process x(t) is convolved with an observation kernel h, the hemodynamic response function (HRF) in fMRI or the indicator transient in calcium imaging, and with the analyst’s filter g, a band-pass or a deconvolution, with the background n, scanner noise, aperiodic 1/f activity, shot and neuropil noise, added between them, Eq. (1). Where a recording has no observation kernel, as in EEG, h drops out and the chain is the filter and the background alone; whatever is inferred from the recording y(t), whether poles, a spectrum or a timescale, carries every layer that is present. **(b)** A kernel pulls the reported pole toward its own. Left: a damped oscillation convolved with the chain’s response. Right: three pole planes. Gray circles are the input poles, four decay times swept across frequency; colored rings are the poles the kernel returns through Eq. (5), for the observation kernel alone (gamma kernels of shape k = 1, 3, 6), a band-pass filter alone (0.08 to 0.8, 0.16 to 1.6 and 0.3 to 3 f_c_) and the two together, paired in that order. Stars mark each kernel’s own pole, Eq. (6), in the matching shade. The narrower the kernel, the further the rings bend toward its star. **(c)** A background mixes its own dynamics in. Left: a damped oscillation plus a background. Right: the same input rings with no background, a white background, and a 1/f background holding 25, 50, or 75% of the variance. Stars mark the background’s own pole, the origin for white, and far out on the real axis for 1/f; the rings close onto it as the share rises, Eq. (2). **(d)** The background can be removed; the observation kernel cannot. Simulated first-order autoregressive records through a k = 3 observation kernel with a white background whose share of each record’s variance is drawn uniformly between 0.20 and 0.80; reported against true decay time, median and 5th to 95th percentile across records. Observation kernel, filter, and background together flatten the ordering (slope −0.04, error 2.4×); dropping the filter restores the ordering but not the error (0.52, 2.4×); the background share is read off the stopband where the observation kernel passes under 2% of its peak, and the recording’s spectrum is flat, recovering it to within 12 percentage points; correcting with Eq. (7) restores most of both (0.66, 1.2×). Frequencies and times are in units of the observation kernel’s half-power frequency f_c_, 0.063 Hz for the slowest plausible HRF (7-s peak).

Each layer is a linear time-invariant system, so convolution keeps every layer’s poles, the complex numbers that set decay times and frequencies. Any dynamical measure therefore reads the whole chain’s poles, and one that summarizes them in a single number, such as a timescale, shifts with each layer. Three properties describe how (P1 to P3). Each is exact under stated assumptions and verified in simulation (Methods).

#### P1. A kernel pulls the reported dynamics toward its own

We summarize a recording by its effective pole, the lag-one ratio of its autocovariance *r*_*x*_ (*l*) at lag *l, µ* = *r*_*x*_(1)/*r*_*x*_(0), whose radius sets the decay time *τ* and whose angle sets the frequency *f* (Methods, Eq.3). The field’s timescale readouts, including the autocorrelation window (ACW-50, the lag at which the autocorrelation halves), read that decay (Supplementary Fig. 1). Because convolution multiplies spectra, a kernel with transfer function *H*(*f*), and so power transfer |*H*(*f*)|^2^ reweights the process’s spectrum, and the effective pole becomes a frequency average weighted by both (Methods, Eqs. 4 and 5), which summarizes all the cascade’s poles (Methods, Eq. 8). For a process flat across the kernel’s passband, such as white noise, it reduces to the kernel’s fixed point (stars, Fig. 1b; Methods, Eq. 6). Otherwise, its distance from that point is bounded by how much the process’s spectrum varies across the passband (Methods, Eqs. 9 and 10). The same holds for the analyst’s filter, with transfer function *G*(*f*) and power transfer |*G*(*f*)|^2^, and for the observation kernel and filter together, with |*G*(*f*)*H*(*f*)|^2^, which compound (Fig. 1b).

#### P2. A background mixes in its own dynamics

Autocovariances of independent sources add, so for the autocorrelation *ρ*(*l*) = *r*(*l*)/*r*(0) of the recording (obs), process (x) and background (bg), a background holding a fraction *η* of the recorded variance gives

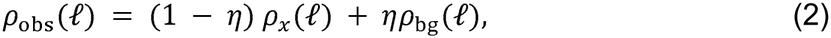

moving the effective pole along a straight line from the process’s own at *η* = 0 to the background’s at *η* = 1 (stars, Fig. 1c). That end point is the origin for a white background and lies far out on the positive real axis for a slow 1/f one. The chain shifts the other dynamical readouts the same way, the decay of a fitted one-step operator, the spectral centroid and, in EEG, the alpha peak frequency (Supplementary Fig. 2).

**Fig. 2:**
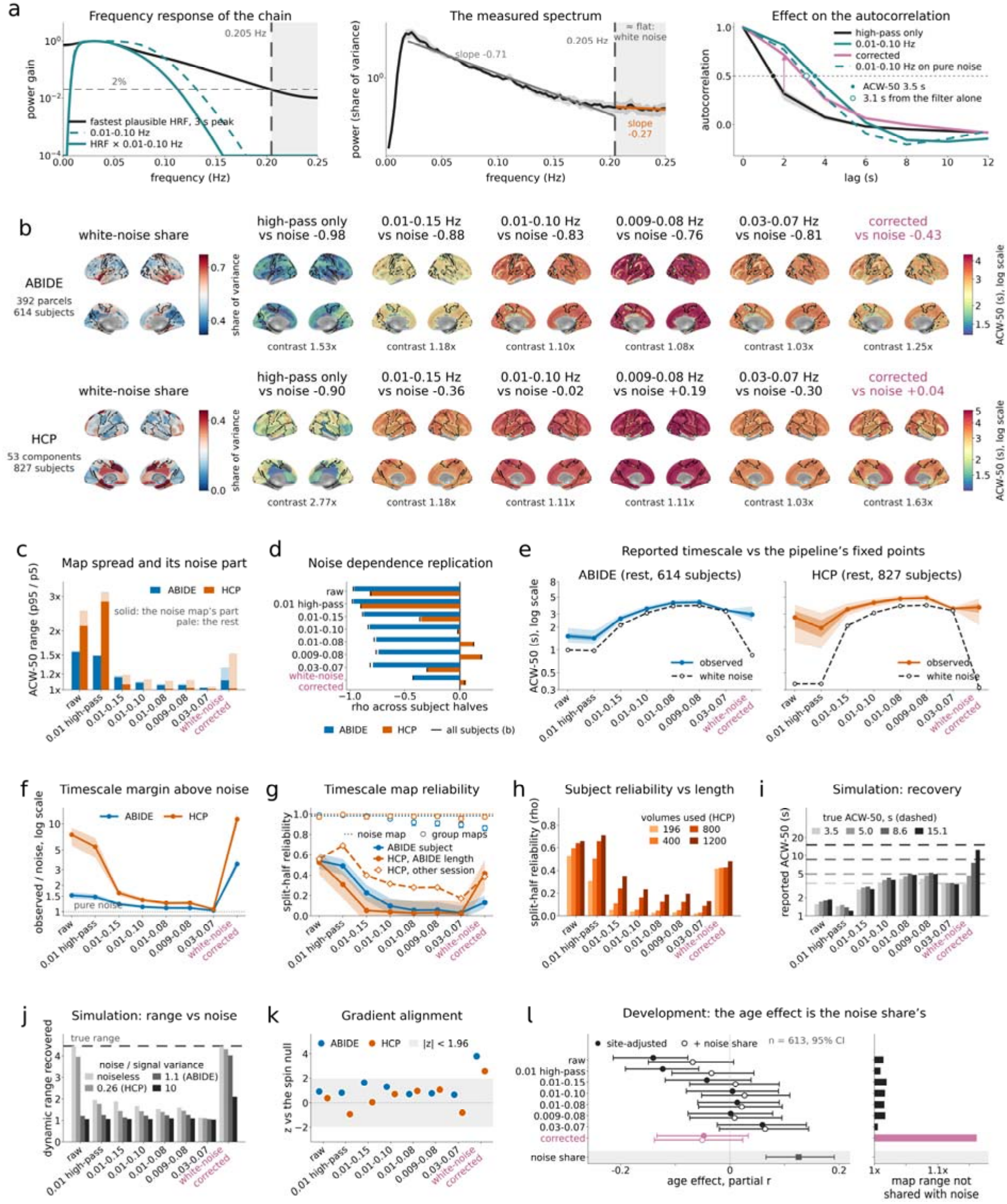
Every fMRI pipeline sits between the filter’s fixed point and the white noise, and only the correction escapes both. **(a)** How the measurement chain acts on ABIDE resting-state fMRI (614 subjects, 310 cortical parcels, repetition time (TR) 2 s). Left: power gain of the fastest plausible hemodynamic response function (HRF; 3 s peak), a 0.01– 0.10 Hz band-pass, and their product. Above 0.205 Hz, the fastest HRF passes less than 2% of its peak power, so what is recorded there carries no recoverable hemodynamically mediated neural signal. Middle: the measured spectrum flattens above that cutoff, so what remains there is white noise. Right: autocorrelation under high-pass only, under 0.01–0.10 Hz, and after correction, which removes the white-noise share read above the cutoff from every lag past zero. The band-pass reports an ACW-50 of 3.5 s; the same filter applied to white noise of the same length gives 3.1 s, so most of the reported timescale belongs to the filter, not the brain. **(b)** Group white-noise-share maps estimated above the 2% cutoff of the fastest plausible HRF (0.205 Hz), beside group ACW-50 maps under six of the pipelines, for ABIDE (392 parcels) and HCP (53 components, 827 subjects). Each title gives the map’s correlation with the noise-share map, and contrast is its 95th/5th percentile ratio. High-pass maps have contrast but mirror the noise map; band-passes lose noise only by reducing contrast and flattening the map; only the corrected map keeps a wide range while loosening its tie to the noise in both datasets. **(c)** The spread of each group map as a p95/p5 range: solid is the part shared with the noise map, pale is the rest. Most of the raw and high-pass range is noise. **(d)** The ACW-50 map of one half of the subjects correlated with the noise map of the other half; ticks give the same-subject value from (b). The noise dependence survives across independent people, so it is not a within-subject estimation artifact. **(e)** Reported timescale against the white-noise fixed point of the same length and TR (median, interquartile and 5th–95th percentile ranges across subjects). Under every band-pass, the reported timescale tracks the white-noise fixed point. **(f)** Observed timescale relative to that fixed point (median, interquartile range); 1 is pure noise. Band-passes sit near 1; the correction lifts the timescale above it because it removes the white noise, but it keeps the HRF, which stays in every fMRI timescale. Raw and high-pass exceed the fixed point, but their maps are noise maps (b–d). **(g)** Split-half reliability of timescale group maps (open circles) and of subjects, including HCP between sessions; dotted lines mark the noise map’s reliability. Group maps are reliable partly because the noise map is; band-passing sharply reduces subject reliability, and the correction restores it in HCP but not in ABIDE. **(h)** HCP subject reliability against the number of volumes used. Longer scans raise reliability under every pipeline, but band-passes remain lowest. **(i, j)** Simulation with the HRF in the loop. (i) Against four true ACW-50 values of the noise-free hemodynamic signal (dashed), only the corrected estimate rises with the truth, while raw, high-pass, and band-passes report relatively flat timescales. (j) Dynamic range recovered as noise grows: band-passes collapse it, while the correction keeps nearly the full range at both datasets’ noise levels and loses it only when noise is ten times the signal. **(k)** Alignment of each group map with the principal gradient, as z against 1,000 spins (gray: |z| < 1.96). Only the corrected maps align beyond chance, in both datasets. **(l)** Development (n = 613, 95% confidence interval, CI): site-adjusted age effect under each pipeline, with and without each subject’s white-noise share as a covariate, beside the noise share’s own age effect. Raw and high-pass effects shrink once the white-noise share is controlled, while the corrected estimator shows no reliable age effect yet keeps the widest map range not shared with the noise map (right).

#### P3. The background’s share is identifiable from the observation kernel’s stopband

Only the second term of Eq. (1) can be removed without a model of *h*. Solving Eq. (2) for the process’s autocorrelation removes it once the background’s share and autocorrelation are known (Methods, Eq. 7). The share is read in a band where the observation kernel passes less than 2% of its peak power, the background has a known form and the filter leaves the band intact; results are stable across other thresholds (Supplementary Fig. 3). Any signal leaking into that band can only bias the share upward, by a bounded amount (Methods). In simulations with the observation kernel always in place, the whole chain loses the ordering of true decay times (slope −0.04) with a 2.4-fold error (Fig. 1d). Dropping the filter restores the ordering (slope 0.52) but not the error. Removing the background with Eq. (7), its share estimated to within 12 percentage points, then restores most of both (slope 0.66, error 1.2×), leaving only the observation kernel’s blur.

**Fig. 3:**
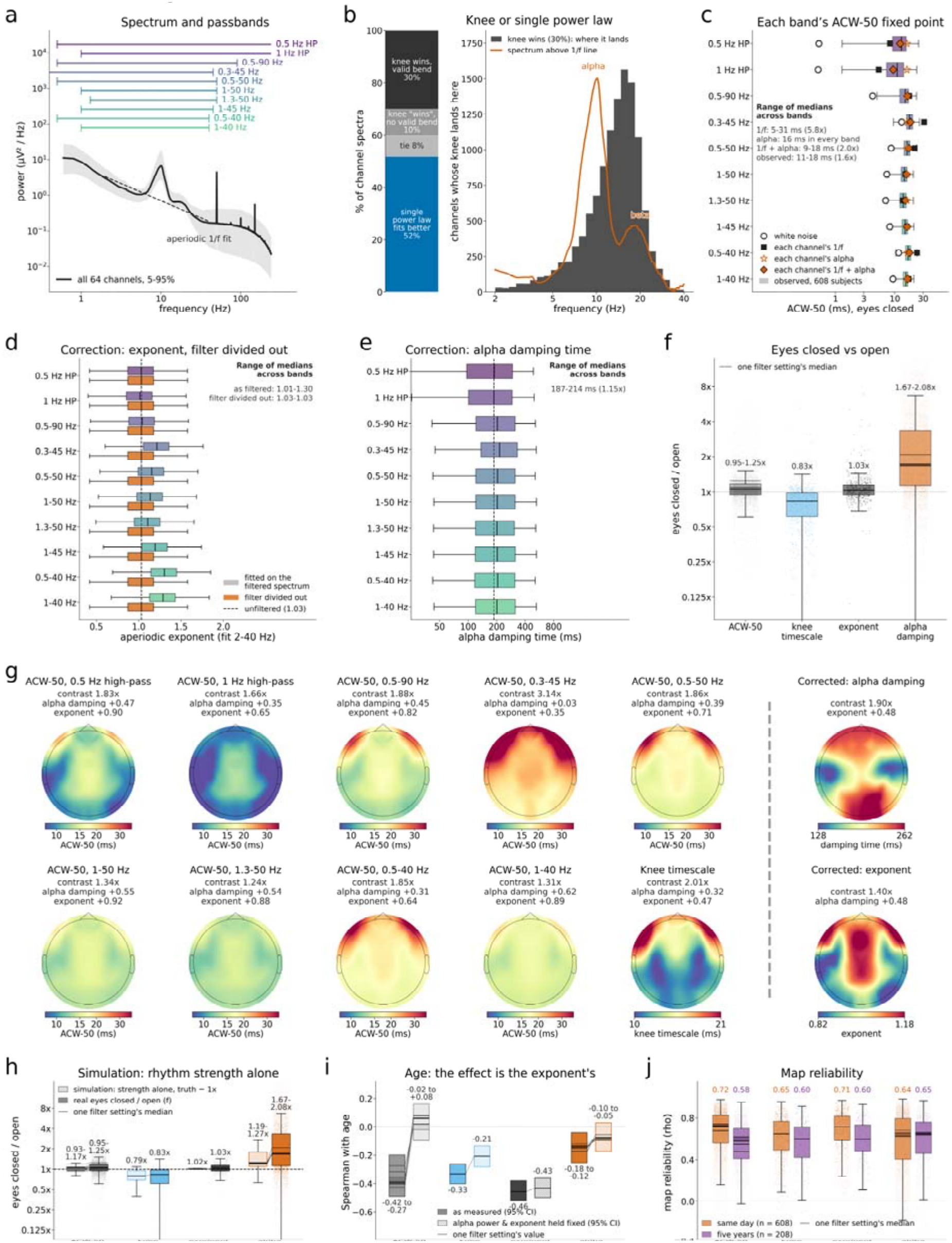
Every EEG pipeline reads the background and alpha through its filter, and separating them recovers two filter-independent readouts. **(a)** The spectrum the filters act on. Eyes-closed resting EEG (Dortmund Vital Study, 608 adults, 64 channels; mean and 5th–95th percentile across channels) with the passbands of the ten pipelines, eight published band-passes and two high-pass (HP) controls. Power falls as 1/f, so a filter’s low edge removes far more power than its high edge. **(b)** Single power-law and knee 1/f fits (specparam, 2–40 Hz, every channel spectrum) compared by BIC. The single power law fits better or equally well in 60% of spectra; in 10% the knee model is preferred without a valid bend inside the fitted range, making it invalid. Valid knees (30%) fall between the alpha and beta peaks (orange), so the bend is the rhythm, not a timescale. **(c)** Each band reports its fixed point. Observed ACW-50 (boxes) beside the same filter applied to white noise, to each channel’s 1/f, to its alpha, and to both. Alpha alone gives the same 16 ms under every filter, while the 1/f alone varies from 5 to 31 ms with the filter. Combined, they reproduce every band (9–18 ms against 11–18 ms observed). The reported timescale is therefore the filter acting on the 1/f background, mixed with alpha’s fixed contribution. **(d**) Correction 1: separating the 1/f exponent. Fitted on filtered spectra, the exponent ranges 1.01–1.30 across pipelines; with each filter’s known response divided out, it returns the unfiltered 1.03 under every one, as it must when the filter is known exactly; the panel checks that the correction is exact. **(e)** Correction 2: separating alpha’s damping time. With each channel’s 1/f, passed through the same filter, subtracted from the autocorrelation, alpha’s damping time, from a damped-cosine fit, is 187–214 ms under all ten pipelines, so the estimate no longer depends on the filter. **(f)** Eyes-closed/open ratio per subject; one box pools the pipelines, and each line within a box plot is one filter pipeline’s median. ACW-50 changes little (0.95–1.25×) and the knee timescale shortens (0.83×), while the exponent is unchanged (1.03×) and alpha damping lengthens (1.67–2.08×) across all pipelines. **(g)** Group maps of ACW-50 under nine pipelines, the knee timescale, and the two corrections (right); titles give each map’s correlation with the corrected maps across channels. ACW-50 tracks the exponent map (+0.65 to +0.92), less so where a high-pass below 1 Hz meets a low-pass at 50 Hz or below (+0.35 to +0.71). As in (c), the filter determines what the map shows. **(h)** A rhythm with damping fixed at 300 ms is added to real eyes-open recordings (27–40 subjects) and raised to eyes-closed strength, so the truth is 1×. Hatched boxes are simulated, and solid boxes are real, from (f). Alpha strength alone moves ACW-50 (0.93–1.17×) and the knee (0.79×) about as much as eye closure does, leaves the exponent at the truth (1.02×), and lengthens the damping readout by 1.19–1.27×, less than the real 1.67–2.08×; at matched strength the real lengthening is 1.38–1.44× (Supplementary Fig. 11). **(i)** Correlation with age (20–70 y) as measured (solid) and with alpha power and the exponent held fixed (hatched), with 95% bootstrap intervals. ACW-50’s age effect (−0.27 to −0.42) falls to near zero, and holding the exponent alone removes most of it. The exponent’s own effect stays near −0.46 (−0.43 with alpha power held fixed), and alpha damping shortens only weakly with age. This suggests that the reported shortening of EEG timescales with age may be an effect of the 1/f exponent. **(j)** Within-subject map correlation on the same day (n = 608) and five years apart (n = 208). All four readouts are similarly reliable (0.64–0.72 and 0.58–0.65), but only ACW-50’s five-year value depends on the pipeline (0.47–0.62). The proposed corrections therefore cost no reliability.

### 2.2 In fMRI, filtering trades the white-noise background for the filter’s timescale, and separating the background avoids the trade

We used two resting-state fMRI datasets that differ in acquisition and cortical division. The first is the Autism Brain Imaging Data Exchange (ABIDE; 614 subjects, 2-s repetition time, 392 parcels, 310 cortical)^17^. The second is the Human Connectome Project (HCP; 827 subjects, 0.72 s, 53 components from independent component analysis, ICA)^18^ (Methods). We read ACW-50, a widely used estimate of intrinsic neural timescales^3,19,20^, from each recording raw, under six published fMRI filters^3,10,13,21-24^, and after the P3 correction. Above 0.205 Hz, where even the fastest plausible HRF^25–27^ passes less than 2% of its peak power, the spectrum is nearly flat (Fig. 2a). The results hold for HRFs peaking at 3–8 s and thresholds of 2–10% (Supplementary Fig. 3). We therefore treat the background as white and predominantly non-neural measurement noise, although resting fMRI can carry signal above 0.2 Hz^28^. In ABIDE, the 0.01–0.10 Hz band-pass reports a median cortical ACW-50 of 3.5 s, and the same filter returns 3.1 s from white noise (Fig. 2a).

Without a low-pass filter, the timescale map is dominated by the background, as P2 predicts. Raw and high-pass ACW-50 maps correlate −0.97 to −0.98 with the white-noise-share map in ABIDE and −0.81 to −0.90 in HCP, also across independent subject halves (Fig. 2b, d). Band-passes weaken this mainly by flattening the map (Fig. 2b, c). As P1 predicts, they also pull the timescale onto the filter’s fixed point, to within 1.03× (ABIDE) and 1.07× (HCP) at 0.03–0.07 Hz (Fig. 2e, f). Only the correction escapes both, keeping map contrast (1.25× and 1.63×) with a tie to the noise map as weak as any band-pass’s (Fig. 2b, c). Because it keeps the HRF, we read the corrected timescale as an ordering across regions, not an absolute value (P1).

A more accurate readout need not be more reliable, as group maps replicate across subject halves at 0.87–1.00 under every pipeline, about as well as the noise map itself. The most reliable single-subject maps are the raw ones, the closest to noise maps. Band-passing drops subject reliability to 0.02–0.23, and the correction is 0.13 (ABIDE) and 0.42 (HCP) (Fig. 2g, h). In simulations with the HRF in the loop and each dataset’s noise level (Methods), the correction recovers the ACW-50 the blurred process shows without noise to within 1% (HCP) and 7% (ABIDE) and keeps 97% and 90% of its range. Band-passes instead compress a 4.4× range to at most 1.4× (Fig. 2i, j).

Only the corrected map aligns with the principal gradient^29^, in both datasets and decompositions (ABIDE Spearman 0.46, spin p ≤ 0.001; HCP 0.34, p = 0.006; every other pipeline p ≥ 0.10; Fig. 2k). This is consistent with the sensory-to-association hierarchy of earlier fMRI studies^3,10,13,30^. Because the corrected timescale keeps the HRF, its ordering could reflect regional differences in the HRF. The map of those regional HRFs estimated by the rsHRF toolbox^31,32^, however, does not align with the gradient, and regressing it out leaves the alignment intact (Supplementary Fig. 4e). Our correction is robust to global signal regression (Supplementary Fig. 5), whereas deconvolving the HRF with the rsHRF toolbox leaves the map tied to the noise and unaligned with the gradient (Supplementary Fig. 4).

**Fig. 4:**
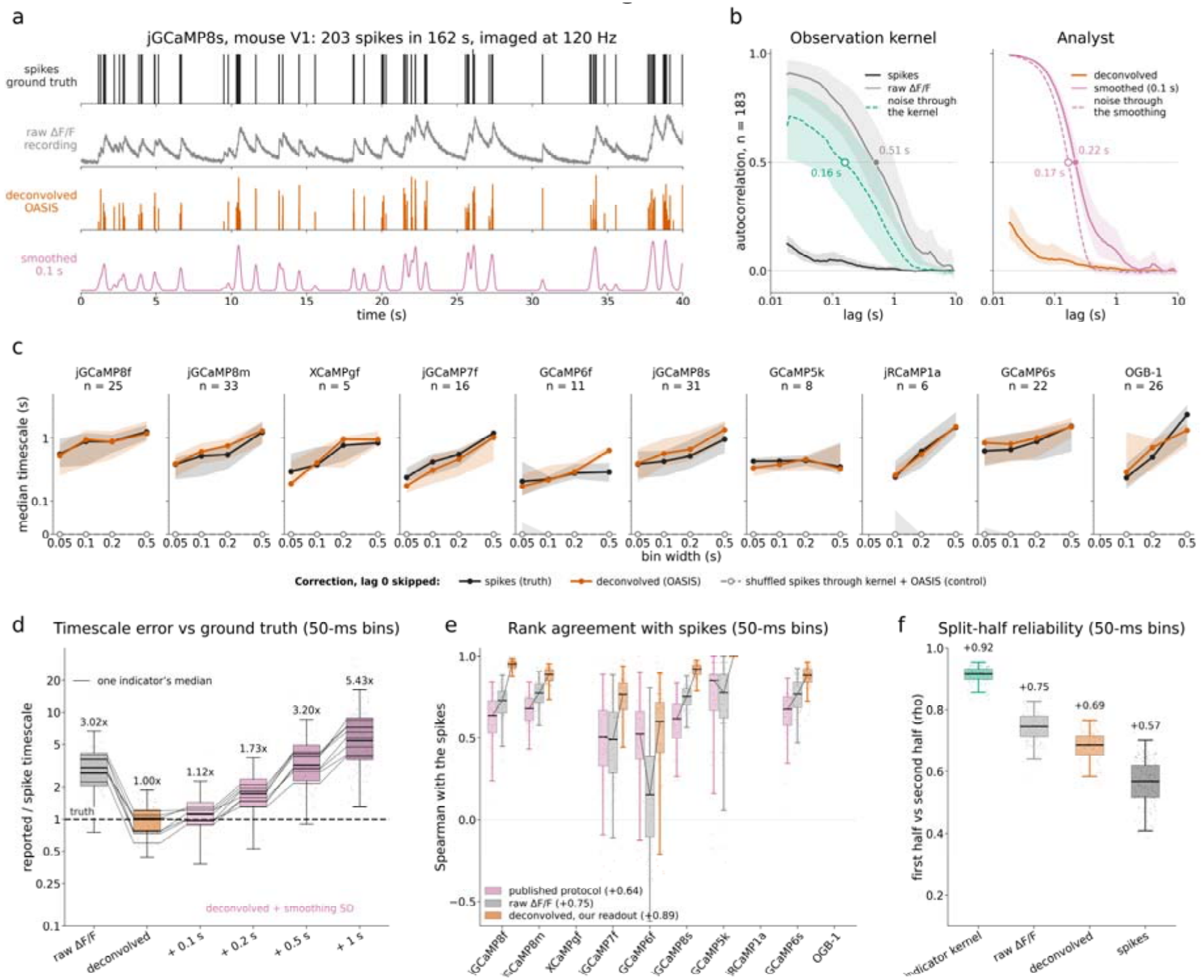
In calcium imaging with ground-truth spikes, indicator and filter pull the timescale toward their own, and removing both recovers it. **(a)** One neuron (jGCaMP8s, mouse primary visual cortex, V1; 203 spikes in 162 s, imaged at 120 Hz): ground-truth spikes recorded simultaneously with the calcium ΔF/F, the ΔF/F deconvolved with OASIS, then a 0.1 s Gaussian smoothing. **(b)** Median autocorrelation across 183 neurons (468 recordings) from ten indicators (ground-truth database of the CASCADE study; shading, interquartile range; dots, median ACW-50). Observation kernel: raw ΔF/F (0.51 s) decays more slowly than the spikes, and the kernel alone, shuffled spikes passed through each neuron’s spike-fitted kernel, already gives a timescale of 0.16 s. Analyst: the smoothed deconvolved trace (0.22 s) falls near the smoothing’s fixed point, shuffled events through the same smoothing (0.17 s), so the filter pulls the reported timescale toward its own. Spikes and deconvolved events never reach 0.5, so ACW-50 cannot be read from them. **(c)** The correction: non-overlapping bins of 0.05–0.5 s, autocorrelation with lag 0 skipped, and the timescale read from the decay beyond it (median and interquartile range per indicator). The deconvolved timescale follows the spikes in most indicators. Control: shuffled spikes passed through the kernel, added noise, and OASIS read a median of 0 at every bin. **(d)** Reported over spike timescale per neuron at 50-ms bins; lines join each indicator’s median. Raw ΔF/F reads 3.02×, deconvolved 1.00×. Adding smoothing of 0.1, 0.2, 0.5, and 1 s raises it to 1.12, 1.73, 3.20, and 5.43×, so the error grows with filter width. **(e)** Spearman correlation with spike timescales within each indicator (bootstrap boxes; lines join medians). The common analysis (0.1-s smoothing, then ACW-50) is shown beside raw ΔF/F and deconvolved events (medians +0.64, +0.75 and +0.89). OGB-1 and jRCaMP1a, imaged at 8–16 Hz, have no 50-ms bin, and XCaMPgf has too few neurons to rank. **(f)** Split-half reliability across neurons (first half against second half of each recording, bootstrap 95% interval). The spike-fitted indicator kernel is the most reliable (+0.92), followed by raw ΔF/F (+0.75), deconvolved events (+0.69), and the spikes themselves (+0.57).

The age-related timescale shortening reported under a high-pass design^8^ appears in ABIDE under raw and high-pass (partial r −0.14 and −0.12). However, the white-noise share also rises with age (+0.13). Controlling it leaves effects whose intervals span zero, and the corrected estimator shows no reliable effect (−0.05; Fig. 2l). The noise share mediates 69% and 85% of the two age effects (Supplementary Fig. 6). The chain also differs between clinical groups. In ABIDE, participants with autism moved more (mean framewise displacement, d = 0.39) and carried a higher white-noise share (d = 0.30), mostly through that motion (d = 0.11 with motion held). Yet no pipeline, ours included, showed a timescale difference between the groups, with or without the noise share held (Supplementary Fig. 7).

### 2.3. In EEG, the field’s timescale mixes the background with alpha under the filter’s pull, and separating them recovers both under every filter

EEG has no observation kernel, so its chain is the background (aperiodic 1/f activity^5,33^) and the analyst’s filter. We used resting-state EEG from the Dortmund Vital Study^34^, 608 adults aged 20–70 recorded with eyes closed and open, repeated the same day and five years later. Ocular artifacts were removed (Methods), and ACW-50 was read under ten pipelines (Fig. 3a) spanning published timescale studies^9,35-41^. The 1/f is neural but counts as background when it follows a single power law, which has no characteristic timescale, rather than bending at a knee whose frequency defines one^7^. A single power law fits as well as or better than a knee in 60% of channel spectra (specparam^5^ fits, 2– 40 Hz, compared by the Bayesian information criterion; Fig. 3b). Most remaining knees fall between the alpha and beta peaks and recur less than half as often once the eyes open and alpha is suppressed (Fig. 3b; Supplementary Fig. 8), so they track rhythms rather than an aperiodic timescale. Where the background has no genuine knee, as these spectra indicate, the single power law recovers alpha’s damping best in simulation, whereas irregular-resampling auto-spectral analysis (IRASA)^42^ is better where a genuine knee exists (Supplementary Fig. 9).

As P1 and P2 predict, each pipeline’s ACW-50 is its filter acting on the 1/f mixed with alpha. Through the ten filters, the fitted 1/f ranges from 5 to 31 ms and the fitted alpha stays at 16 ms, and together they reproduce the observed 11–18 ms (Fig. 3c). The single power law, fitted outside the alpha and beta bands, identifies the background for Eq. (7), and separating it yields two readouts. The exponent, 1.01–1.30 as filtered, returns the unfiltered 1.03 under every pipeline once the filter’s known response is divided out (Fig. 3d). Alpha’s damping time, fitted after subtracting the filtered 1/f, reads 187–214 ms under all ten (Fig. 3e).

The readouts disagree on the eyes-closed effect (Fig. 3f). ACW-50 changes little and inconsistently (0.95–1.25×), although shortening has been reported at 1–40 Hz^37^. The knee timescale shortens (0.83×), the exponent is unchanged (1.03×), and alpha damping lengthens 1.67–2.08× under every pipeline. The reported shortening reappears before ocular artifact removal (0.84× at 1–40 Hz), because blinks add slow background to the eyes-open recording (P2; Supplementary Fig. 10). Injecting a rhythm of fixed 300-ms damping into real eyes-open recordings and raising it to eyes-closed strength reproduces the ACW-50 and knee-timescale changes and leaves the exponent unchanged (Fig. 3h). Those changes thus reflect alpha’s strength, not its dynamics. The same injection lengthens the damping readout by up to 1.49× (Supplementary Fig. 11a), as a weak rhythm shares its band with the recording’s existing alpha-band activity (P2). The observed lengthening exceeds this and persists at matched alpha strength (1.38– 1.44×; Supplementary Fig. 11b, c). Alpha’s damping itself therefore lengthens with eyes closed, though by less than the unmatched ratio suggests. Separating the 1/f also reverses the eyes-closed shift in alpha peak frequency (Supplementary Fig. 2e).

As in fMRI, the background dominates the timescale map. ACW-50 maps track the exponent map (Spearman up to +0.92), to a degree set by the filter (Fig. 3g). The corrected damping and exponent maps resemble each other across channels (Spearman +0.48) only through shared scalp position, falling to +0.08 with position held fixed (Supplementary Fig. 12). The reported age shortening of EEG timescales^7,35,36^ appears under every pipeline (Spearman −0.27 to −0.42) but vanishes once alpha power and exponent are held fixed. The exponent accounts for most of this, and its own age effect remains (−0.46, and −0.43 with alpha power held fixed), while alpha damping shortens only weakly (Fig. 3i). Reliability again does not track accuracy, as all four readouts reproduce their maps similarly within a day (0.64–0.72) and over five years (0.58–0.65; Fig. 3j).

### 2.4. In calcium imaging, ground-truth spikes confirm the chain’s distortions, and separating the chain recovers the spikes’ timescale

Calcium imaging carries every layer of the chain, with the ground truth recorded alongside. We used 183 neurons (468 recordings, ten indicators) from the ground-truth database of the CASCADE spike-inference method^43,44^, each imaged while its spikes were recorded electrically (Fig. 4a; Methods). The observation kernel is the indicator’s transient. The filter comes from a common calcium analysis^4^, which deconvolves with the online active set method to infer spikes (OASIS)^45^ and then smooths with a 0.1-s Gaussian before reading ACW-50. The background is the white part of the deconvolved signal, the random timing of single spikes (neural) and photon shot noise (non-neural). Being white, both affect only lag 0 of the autocorrelation (P2), so our separation technique, which reads the autocorrelation from lag 1 onward (Methods), removes them and keeps every later-lag correlation between spikes.

As P1 predicts, kernel and filter both pull the timescale toward their own (Fig. 4b). Raw ΔF/F, the fluorescence change relative to baseline, reads 0.51 s, far slower than the spikes, and the indicator by itself (shuffled spikes through each neuron’s fitted kernel) already gives 0.16 s. The common analysis reads 0.22 s, close to the 0.17 s its smoothing returns from shuffled events, its fixed point, as for fMRI band-passes. Analysts smooth because deconvolved events are mostly white background, but the smoothing then pulls the timescale onto its fixed point.

With a white background, Eq. (7) reduces to discarding lag 0, so we read deconvolved events as spike-count studies read spikes^2^, from the decay of 50-ms bin counts beyond lag 0 (Methods). Deconvolved events then match the spikes per neuron (median 1.00×, interquartile range 0.77–1.23, n = 145), whereas raw ΔF/F reads 3.02× (Fig. 4d). The match holds across bin widths in most indicators (Fig. 4c; Supplementary Fig. 13). Shuffled spikes passed through kernel, noise and OASIS read 0, so the readout adds no timescale of its own. Within each indicator, the readout keeps the neurons’ order better than raw ΔF/F or the common analysis (Fig. 4e). It also improves the ordering of timescales read from spikes inferred by CASCADE^43,44^ (Supplementary Fig. 14). With smoothing added back, the error grows with its width, to 5.43× the spikes’ at 1 s (Fig. 4d). Reliability again does not track accuracy, since in split halves the indicator kernel gives the most reliable timescale, above raw ΔF/F, deconvolved events and the spikes themselves (Fig. 4f). Raw ΔF/F thus inherits its reliability from the indicator, as fMRI maps do from the noise map.

## 3. DISCUSSION

Dynamics such as timescales read from a recording are routinely taken as properties of the brain^3,6^. Our results show that much of what they report is the measurement chain’s dynamics mixed with the brain’s, each layer pulling the result toward its own within a stated bound (Fig. 1). The account is exact when the observation kernel and filter are linear and time-invariant and the process is stationary. The brain process itself need not be linear, although resting large-scale activity is well described by linear models^14^. The account held in three modalities with different chains (Figs. 2–4). Earlier work noted parts of the chain’s influence one modality at a time, such as measurement noise shortening fMRI autocorrelation^11^, aperiodic activity mistaken for rhythms in EEG^5^ and indicator kinetics altering calcium statistics^12^. These are the same effect of the same measurement chain.

The chain’s contribution has gone unnoticed partly because the field’s usual check, test–retest reliability^46^, rewards whatever replicates. The observation kernel and analyst’s filter are mostly identical across sessions, and the background’s share is itself reproducible (Fig. 2g), so readouts that follow the chain reproduce well. In all three modalities, such readouts were as reliable as our correction or more so (Figs. 2g, h, 3j and 4f). In calcium imaging, the indicator’s kernel alone was more reliable than the spikes it was fitted to (Fig. 4f). Removing physiological noise likewise lowers the reliability of functional connectivity while likely raising its validity^46,47^. Reliability is necessary for a dynamical measure but cannot establish validity, which requires ground truth or simulations with the observation kernel in the loop.

Differences in reported dynamics between regions, ages, states or clinical groups^3,7-10^ can therefore arise from the background’s share or dynamics, a rhythm’s strength, or an indicator’s speed, not the dynamics they are taken to measure. Each of these varies in known ways, as measurement noise rises with head motion^48,49^, the 1/f exponent flattens with age^50^, and when the eyes close, alpha strengthens^51^ and blink artifacts disappear. Reported timescale differences run in the directions these changes predict, shorter with age^7,8,35^ and with eyes closed^37^, yet have been read as differences in the brain’s dynamics. In our data, the noise share accounted for most of the fMRI age effect and the exponent for most of the EEG age effect, alpha strength and eye artifacts accounted for the EEG eyes-closed changes, and alpha’s damping lengthened under every filter (Figs. 2l, 3f, h, i). Until this mixture is separated, a difference cannot be attributed to brain dynamics from that readout alone. Checking timescales against temporal signal-to-noise ratio^13,21^ does not separate it, as it measures no layer of the chain.

The chain also explains why pipelines disagree. Studies of fMRI timescales in overlapping HCP cohorts reported opposite age effects, shorter with age under a high-pass filter and lengthening with age in youth under a band-pass^8,13^. With cohorts shared, what differs is the pipeline, filter and timescale estimator, and the filter alone can change the answer. In our data, a band-pass pulls every region and subject toward one fixed point and leaves no reliable age effect (Fig. 2e, f, l). None of this implies the reported effects are absent from the brain. Only the chain-separated map aligned with the principal gradient in both datasets and decompositions (Fig. 2k), the sensory-to-association ordering that spiking and intracranial recordings show without a hemodynamic chain^2,7^. Earlier fMRI reports compared transmodal with unimodal networks^10,30^, mapped the hierarchy^3^ or aligned a band-passed, global-signal-regressed timescale map with the sensory-association axis^13^. Here, the transmodal–unimodal contrast appears under the field’s pipelines in ABIDE but reverses under several pipelines in HCP, most under the high-pass, whereas the correction finds it in both (Methods). A band-pass filter compresses the hierarchy toward the filter’s fixed point rather than erasing it (Fig. 2e, f), so whether a filtered map still aligns depends on sample size, resolution and estimator, unlike the corrected timescale map.

Our corrections separate what each recording identifies and state what remains. They remove the white background in fMRI, leaving the HRF (Fig. 2a, i, j), and the lag-0 background in calcium imaging (Fig. 4c, d). In EEG, they separate the 1/f, brain activity that varies with age, task and cognitive state^5,50^ but has no characteristic timescale over the fitted range (Fig. 3b, d, e). Every filter, whichever frequencies it cut, moved the reported timescale, and against the spikes the error grew with its strength, so no filter is neutral (Figs. 2e, 3c and 4d). Three practices follow for any pipeline, corrected or not. First, report each dynamical measure beside its fixed point, the pipeline’s output for the background, a calibration with precedent in fluctuation analysis^52^. Second, repeat group and state comparisons with the background (its share in fMRI, its exponent in EEG) and rhythm power held fixed. Third, state the layers that remain in an estimate and keep claims to what survives them. None of these needs new data, only one more pipeline pass on the background, a covariate from the same recording and a statement of what the estimate still contains.

What the corrections leave in place marks the scope of our claims. First, no fMRI analysis of dynamics, ours included, removes the HRF without assumptions. The HRF differs across regions, people, age and disease^25^, and inverting it requires an HRF assumed or estimated jointly with the dynamics^32^. Our corrected fMRI timescales therefore remain pulled toward the HRF (P1) and support orderings across large-scale systems, not absolute values. Second, each correction rests on a background model, white in fMRI and a single power law in EEG, which held where tested (Figs. 2a and 3b) but leaves colored background in place. Examples are structured physiological interference inside the hemodynamic passband and physiological power aliased into the stopband, which would bias the share upward. Each correction also assumes an additive background uncorrelated with the process, not neural components interacting with the dynamics being read. Third, the theory treats each process as stationary and summarizes it by one effective pole. Single neurons, however, carry several timescales^53^, which is why the spike timescale grew with the counting window (Fig. 4c), and alpha may at times depart from a damped linear rhythm^54^. The damping readout is accurate only when the rhythm dominates its band (Fig. 3h), and the eyes-closed comparison at matched alpha strength is between people, not within each person (Supplementary Fig. 11). Within these bounds, the calcium data provide the strongest support for the account, as the predicted distortions and their correction were confirmed there against recorded spikes (Fig. 4).

Because the account needs only linearity and the autocovariance, it directly covers the eigenvalue of a fitted one-step vector autoregressive operator^6,14^, which is the effective pole (Supplementary Fig. 1). The distortions also held across modalities for other dynamical readouts, such as fitted-operator decay times and spectral peaks and centroids (Supplementary Fig. 2). The account should extend to any recording with its own observation kernel, such as functional near-infrared spectroscopy or voltage indicators^55,56^. The stakes are highest where dynamics are proposed as markers of disease, development or conscious state^7,9,10,15^. A marker that follows measurement noise or the pipeline measures the recording, not the person, and is unlikely to transfer across scanners and laboratories. If the chain goes unreported, part of what the field learns about how the brain works is how it is recorded. Reporting the chain beside the dynamics makes results comparable across modalities and pipelines and the differences that remain interpretable.

## 4. METHODS

### 4.1. Notation and assumptions

Throughout, *x*(*t*) is the brain process whose dynamics are read, *h* the observation kernel, g the analyst’s filter, *n*(*t*) the background and *y*(*t*) the recording of Eq. (1). P1 to P3 assume that (i) *x, n* and their filtered versions are zero-mean and wide-sense stationary and (ii) *h* and g are linear, time-invariant and stable. They also assume that (iii) n is uncorrelated with x at every lag, an additive background rather than neural components that interact with the process, and (iv) autocovariances are population values, with finite-record error entering only through the simulations and the data. Spectra are those of the sampled signals on 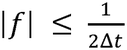, with Δ*t* the sampling interval. A kernel’s power transfer is therefore its continuous transfer folded onto that band^57^, equal to |*H*(*f*)|^2^ when the kernel passes negligible power above the Nyquist frequency. The effective pole is written for a complex-valued process, such as an analytic signal or one mode of a fitted operator, so that its angle carries frequency. For a real-valued process the same ratio returns its real part.

### 4.2. The effective pole

The effective pole is the simplest number a timescale readout can compress an autocorrelation into, and what a fitted linear operator returns for each of its modes. For a stationary process *x* sampled at interval Δ*t*, it is the lag-one ratio of the autocovariance,

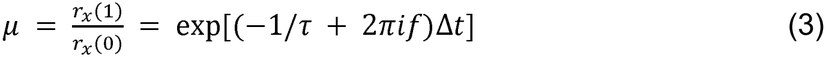

where *r*_*x*_(*ℓ*) is the lag-*ℓ* autocovariance of *x*, so that the decay time *τ* sits in the radius of *µ*, and the frequency *f* in its angle. A process with a single pole has autocovariance *r*_*x*_(*ℓ*) = *µ*^|*ℓ*|^, and therefore the spectrum *S*_*µ*_(*f*) = (1 − |*µ*|^2^)/|1 − *µ e*^−*i*2*πf* Δ*t*^|^2^, a peak at the pole’s own frequency whose half-width 1/(2*πτ*) is set by its decay.

### 4.3. Observation kernels and fixed points

A kernel reaches the readout only through the power it passes at each frequency. With *H*(*f*) the observation kernel’s transfer function, that fraction is |*H*(*f*)|^2^, which for the observation kernels considered here takes the form

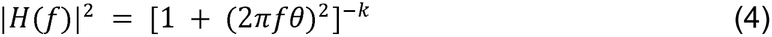

with *θ* its width in seconds and *k* its shape, *k* = 1 being the exponential decay of a calcium indicator and larger k the smoother, delayed HRF. Its half-power frequency is 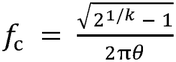. Frequencies in Fig. 1b to d are given in multiples of *f*_c_, which is 0.063 Hz for the slowest plausible HRF (7-s peak).

Without a background, convolution multiplies the spectrum *S*_*µ*_(*f*) of a single-pole process (Eq. 3) by this power transfer, and the lag-one ratio of the recording becomes

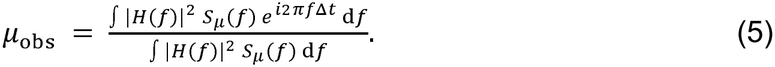

The integrals run over |*f*| ≤ 1/(2Δ*t*). It is a frequency average weighted by both the process and the kernel, which summarizes all the cascade’s poles (Eq. 8). For a process flat across the kernel’s passband, such as white noise, Eq. (5) reduces to the kernel’s fixed point *µ*_*H*_,

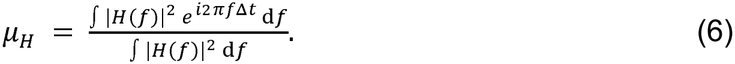

The fixed point of a pipeline is what its readout returns from an input without dynamics of its own. For the effective pole it is *µ*_*H*_ of Eq. (6). For any other readout it is the median readout of white (or, where stated, 1/*f*^*β*^) noise of the record’s own length and sampling interval passed through the same pipeline. This used 100 surrogate columns per record in fMRI and 64 columns in 50 draws per setting in EEG, checked against the exact population value from the filtered spectrum. Reported timescales are compared with their fixed point as a ratio (Figs. 2e,f, 3c and 4b).

### 4.4. Identifying and removing the background (P3)

The background shares the signal’s band and cannot be filtered out, but its autocorrelation is known once its share is and can be subtracted. Solving Eq. (2) for the process’s own autocorrelation gives

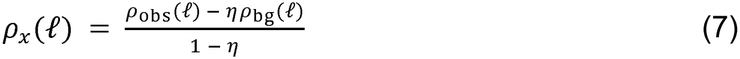

where *ρ*_bg_ is the background’s autocorrelation, a delta at lag 0 when it is white and its fitted autocorrelation otherwise, and *η* its share of the recorded variance. Equation (7) needs a band *B* in which the observation kernel passes at most a small fraction *ε* of its peak power, so that what is recorded there is background up to a bounded leakage (derivation below). It also needs a known spectral form of the background in *B*, white in fMRI and calcium imaging and a power law in EEG, and an analyst’s filter that leaves *B* intact, which is why the correction applies no low-pass. The observation kernel is not removed, as Eq. (7) returns the autocorrelation of *g* * *h* * *x*.

In fMRI, *B* lies above the frequency at which the fastest physiologically supported HRF passes less than *ε* = 2% of its peak power. That HRF is a double-gamma peaking at 3 s, at the fast end of the peaks reported in humans^25-27,58^, which puts the cutoff at 0.205 Hz for a 2-s repetition time and 0.204 Hz for 0.72 s. The share is 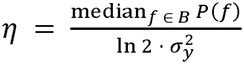, with *P*(*f*) the periodogram and 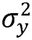 the variance of the record. White-noise periodogram ordinates are approximately exponential variates whose median is ln 2 times their mean^16^, so the estimate is unbiased up to that factor and insensitive to narrow peaks. It is capped at the physical limit *η* ≤ 1 − *ρ*_obs_(1). A slower HRF or a looser floor only lowers the cutoff, so the band stays background for every HRF at least as slow. Across peaks of 3–8 s, spanning those reported^25,59,60^, and floors of 2–10%, the corrected ABIDE timescale moves from 2.94 to 3.16 s and its error against ground truth stays within 3–8% (Supplementary Fig. 3).

EEG offers no such stopband and calcium imaging needs none. In EEG the background is the single power law fitted to the spectrum between the rhythms (below), passed through the setting’s filter before its share and autocorrelation enter Eq. (7). In calcium imaging the background is white and the readout of Eq. (11) uses only the shape of *ρ*_obs_ beyond lag 0, so discarding lag 0 removes it without estimating η.

### 4.5. Derivations of P1 to P3 and their limits

The effective pole is not, in general, a pole of the cascade. When the cascade’s autocovariance is a sum of decaying modes, 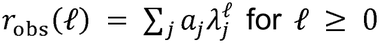 for *l* ≥ 0, with λ_*j*_ the poles of the process, the kernel and the filter and *a*_*j*_ their residues, the lag-one ratio is

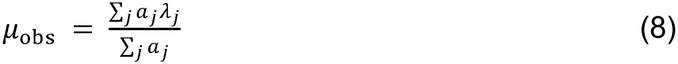

This combines the cascade′s poles with weights that sum to one but need not be positive, so *μ*_obs_ can lie outside their convex hull. A process with pole 0.86 + 0.27*i* passed through a first-order kernel with pole 0.6 returns 0.94 + 0.24*i*, which decays more slowly than either. The poles themselves never move, and P1 to P3 describe how this summary moves. Any other second-order readout, such as ACW-50, an autoregressive fit or the eigenvalue of a fitted operator, is a different functional of the same autocovariance, and so of the same spectrum |*G*(*f*)*H*(*f*)|^2^*S*_*x*_(*f*) + |*G*(*f*)|^2^*S*_*n*_(*f*), with *S*_*x*_ and *S*_*n*_ the spectra of the process and the background. It is subject to the same chain but not to the same formula.

**P1**. By the Wiener–Khinchin theorem^57^, *r*_obs_(*l*) = ∫ *S*_obs_(*f*)*e*^*i*2*πfl*Δ*t*^d*f*, and without a background *S*_obs_ = |*H*|^2^*S*_*x*_, which gives Eq. (5) under assumptions (i), (ii) and (iv). Writing *E*_*H*_ and Cov_*H*_ for the mean and covariance over frequency under the kernel′s normalized power, 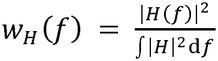, Eq. (5) becomes

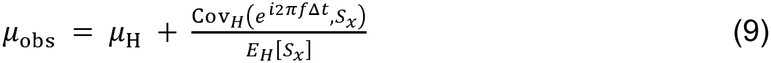

with *µ*_H_ the fixed point of Eq. (6). The variance of *e*^*i*2*πf*Δ*t*^ under *w*_*H*_ is 1 − |*µ*_H_|^2^, so the Cauchy–Schwarz inequality bounds the distance to the fixed point,

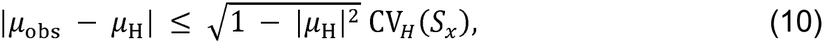

where CV_*H*_ (*S*_*x*_) is the coefficient of variation of the process′s spectrum across the kernel′s passband. The bound is zero when that spectrum is flat across the passband, which is Eq. (6), and shrinks as *μ*_H_ approaches the unit circle. For the observation kernels of Fig. 1b, |*μ*_H_| rises from 0.57 at *k* = 1 to 0.74 and 0.78 at *k* = 3 and 6, for kernels band-limited at the Nyquist frequency as in the simulations (the aliased exponential gives 0.47 at *k* = 1). It is a bound, not a monotone law. A broad kernel acting on a narrow-band process can move *μ*_obs_ away from *μ*_H_, as the example above does. In 3,000 random pairs of kernel and process spectra, Eq. (9) held to machine precision and Eq. (10) was never violated.

**P2**. Under assumption (iii), autocovariances add, *r*_obs_ = *r*_*x*_ + *r*_bg_, where *x* and bg now denote the process and the background as they reach the recording, which gives Eq. (2) with *η* = *r*_bg_(0)/*r*_obs_(0). A background correlated with the process would add the cross-covariances, which Eq. (2) omits. At lag one, Eq. (2) gives *μ*_obs_ = (1 − *η*)*μ*_*x*_ + *ημ*_bg_ exactly, so the effective pole moves along the straight line from the process′s to the background′s. Other readouts share the endpoints but not the path. The dominant root of the second-order autoregressive fit used in Fig. 1c moves along a curve, and ACW-50 of two monotonically decaying autocorrelations lands between the components′ values, because the mixture is at least one half at the shorter crossing and at most one half at the longer. A white background has *ρ*_bg_(*l*) = 0 for *l* ≥ 1, so *ρ*_obs_(*l*) = (1 − *η*)*ρ*_*x*_(*l*) there, and ACW-50 falls to the first lag once *η* ≥ 1/2.

**P3**. In a band *B* where the chain passes at most a fraction *ε* of its peak power, *S*_obs_ = |*GH*|^2^*S*_*x*_ + *S*_bg_, *so the background level read there exceeds the truth by at most the leakage ε max*|*GH*|^*2*^ *max*_*B*_ *S*_*x*_. Hence *η* can only be overestimated, by at most that leakage relative to the recording′s variance, with *ε* = 0.02 here.

#### Errors in the share and a drifting background

With a white background, Eq. (7) divides *ρ*_obs_ (*l*) by 1 − *η* at every lag *l* ≥ 1, so an estimate *η* + *δ* scales the whole corrected autocorrelation beyond lag 0 by one constant, 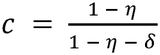. The shape of the decay is therefore unchanged, and so is any readout drawn from that shape alone, such as a decay fitted from lag 1 with a free amplitude or the angle of the effective pole. Only a readout that compares the autocorrelation with a fixed level, such as ACW-50, moves. For an exponential decay with time constant *τ*, ACW-50 becomes *τ* ln 2*c*, a shift of *τ* ln 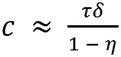 for small *δ*. Leakage, which can only make *δ* positive, can therefore only lengthen it, and an error shared across regions keeps their ordering, because *τ* ln 2*c* rises with *τ*. A background whose strength drifts over the record, *n*(*t*) = *σ*(*t*)*w*(*t*) with *w* white and independent of *σ*, still has *E*[*n*(*t*)*n*(*t* + *l*)] = 0 for *l* ≠ 0. Its time-averaged autocovariance therefore remains a delta at lag 0, and Eq. (2) holds exactly with *η* the record′s mean share. Its expected periodogram is flat at the mean level, so the stopband reads that mean share. A background whose spectrum changes shape, not only level, is no longer white and falls under the limits stated in the Discussion.

### 4.6. Simulations of the chain (Fig. 1)

**Fig. 1b**. Four decay times, at radii 0.25, 0.50, 0.75 and 0.93 of the unit circle, are each swept through 70 frequencies from zero to the Nyquist frequency and mirrored to the full circle, for 280 computed input poles per panel, with the recording sampled at 0.12/*f*_c_. Each input is a damped oscillation, and its image is the pole that the lag-one ratio returns from the kernel’s output, computed exactly from the kernel’s own autocorrelation through Eq. (5). The observation-kernel family is Eq. (4) at *k* = 1, 3, 6. The analyst’s filter is a zero-phase second-order Butterworth band-pass at 0.08 to 0.80, 0.16 to 1.56 and 0.30 to 3.0 *f*_*c*_, and the composite pairs them in that order. The star marks *µ*_*H*_ of Eq. (6) for each family member.

**Fig. 1c**. The same input rings, with a white or a 1/*f* background holding 25, 50 or 75% of the variance. Backgrounds are specified by their autocorrelation, a delta for white and (1 + *ℓ*)^−0.6^ for 1/*f*. The recording’s autocorrelation follows Eq. (2), and its pole is the dominant root of a second-order autoregressive fit over 14 lags, which is also how the stars, the backgrounds’ own poles, are obtained.

**Fig. 1d**. Ten decay times from 0.30 to 3.0/*f*_*c*_, each as 100 first-order autoregressive records of 200 samples at 0.128/*f*_*c*_, passed through the *k* = 3 observation kernel of Eq. (4), with a white background whose share is drawn uniformly between 0.20 and 0.80 for each record. Each pipeline reads the decay time as the 1/e crossing of the autocorrelation, taken from the process itself, from the recording after the 0.16 to 1.56 *f*_*c*_ band-pass, from the recording as it is, and from the recording after Eq. (7). Each is scored by the slope of its median reported decay against the decay read from the process itself on log axes, and by the typical factor by which it is off. That reference (median 0.28–1.69/*f*_c_) falls below the generating decay times at long decays because each record holds only 200 samples.

### 4.7. Timescale readouts

ACW-50 is the first lag at which the autocorrelation falls to 0.5^19,20^, linearly interpolated between samples, read from each region’s, channel’s or neuron’s series after the pipeline in question, with group maps taken as means over subjects. Spikes and deconvolved events are read instead by counting them in non-overlapping bins of width *w*, forming the autocorrelation *r*(*k*) of the counts, discarding lag 0 and reading

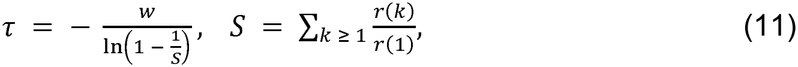

exact for an exponential decay and dependent only on the shape of *r* beyond lag 0, so that the white background at lag 0 does not enter (P3). Lags run to 5 s or a quarter of the record, whichever is shorter. A record whose *r*(1) does not exceed 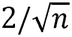 for *n* bins has no resolvable dynamics and reads 0. Bins of 50 ms are reported, following spike-count studies^2^, and 0.05–0.5 s are shown in Fig. 4c and Supplementary Fig. 13.

### 4.8. Ethics

We analyzed only publicly available, de-identified data. ABIDE, the Human Connectome Project and the Dortmund Vital Study collected their recordings with the approval of the responsible ethics committees and the informed consent of every participant. The CASCADE recordings were made under the animal-care approvals of the original studies. This secondary analysis required no further ethics approval.

### 4.9. fMRI: datasets

The two datasets differ in cohort, repetition time and parcellation, so a result both return is unlikely to belong to either pipeline.

#### ABIDE

We used the Preprocessed Connectomes Project release of ABIDE I^61^, processed with the Configurable Pipeline for the Analysis of Connectomes^62^ (24 motion parameters^63^, five CompCor components^64^ and linear and quadratic trends regressed, with no band-pass and no global signal regression) and parcellated with the Craddock 400 atlas^65^ (392 parcels). We kept the nine sites acquired at a 2-s repetition time and every subject with at least 60 volumes. This left 614 subjects (292 with autism, 105 female) aged 6–56 years, with 146–296 volumes per record (median 196). Parcels were assigned to the seven Yeo networks by voxel overlap^66^, and only the 310 cortical ones enter the statistics. Age, sex, diagnosis and mean framewise displacement are the release’s phenotypic values (613 subjects). Time series were z-scored.

#### HCP

From the S1200 release^18^, we used 827 subjects with two resting-state runs on different days (REST1_RL and REST2_RL, 1,200 volumes, 0.72-s repetition time), decomposed by NeuroMark 1.0 spatially constrained ICA^67^ into 53 components. The 44 in the auditory, sensorimotor, visual, cognitive-control and default-mode domains are treated as cortical. The scans had been preprocessed with the HCP minimal preprocessing pipelines^68^ and resampled to 3-mm isotropic voxels^67^ before the decomposition. Component time courses were used as emitted, with no detrending, despiking or filtering, so that “raw” is unfiltered, and z-scored per session. REST1 carries every analysis and REST2 only the between-session retest. For surface rendering and the gradient analysis each voxel was assigned to the component with the largest weight there.

### 4.10. fMRI: pipelines, correction and analyses

#### Pipelines

Each record was analyzed raw, after a 0.01 Hz high-pass and after the band-passes 0.01–0.15, 0.01–0.10, 0.01–0.08, 0.009–0.08 and 0.03–0.07 Hz of published fMRI analyses^3,10,13,21-24^, all zero-phase second-order Butterworth filters^13^. Our correction removes each record’s linear and quadratic trends by least squares, applies no filter, estimates *η* above the stopband cutoff (0.205 Hz in ABIDE, 0.204 Hz in HCP) and reads ACW-50 from the autocorrelation corrected by Eq. (7). The noise-share maps used as the reference in Fig. 2 are the same estimate on the high-passed series, so that every pipeline is compared with one noise map.

#### Maps and reliability

Contrast is the ratio of a group map’s 95th to 5th percentile. The part of a map’s spread shared with the noise map (Fig. 2c) is the standard deviation of its log values times the absolute value of its correlation with the noise map. Noise dependence (Fig. 2d) is the Spearman correlation between the group map of one random half of the subjects and the noise map of the other half (median over 200 splits). Subject reliability is the Spearman correlation between the cortical maps of the first and second halves of a record, on the first 196 volumes to match ABIDE’s length (Fig. 2g,h) and on the full record where stated. Group-map reliability is the correlation between the group maps of two random halves of the subjects (200 splits). The HCP retest is the correlation between a person’s REST1 and REST2 maps, beside the same statistic for different people (Supplementary Fig. 4). Confidence intervals are bootstrap percentiles over subjects (2,000 resamples).

#### Ground truth (Fig. 2i,j)

First-order autoregressive processes with 16 decay times from 0.25 to 32 s were generated at 0.1-s resolution and convolved with a double-gamma HRF^58^ with parameters chosen here (peak 5 s, dispersion 1, undershoot ratio 0.15). They were sampled at a 2-s repetition time for 196 volumes (64 realizations per decay time), z-scored and mixed with white noise at seven signal-to-noise ratios including the medians measured in HCP and ABIDE. Each pipeline read ACW-50 as on the data. The truth is the ACW-50 of the noiseless blurred process, accuracy is the median absolute relative error at each dataset’s noise level, and the recovered range is the ratio of the largest to the smallest median readout.

#### Gradient and age

The principal gradient was computed with BrainSpace^69^ from its Schaefer-400 group connectome (diffusion-map embedding, normalized-angle kernel, first component, signed so that default-mode parcels score above visual ones)^70^. Gradient and group maps were projected to the fsaverage5 surface by the most frequent parcel label per vertex. Their vertex-wise Spearman correlation was tested against 1,000 random rotations of the gradient on the sphere, mirrored for the right hemisphere^71^, with two-sided p = (count + 1)/1,001 (Fig. 2k). The transmodal–unimodal contrast is each subject’s median ACW-50 over transmodal regions (default, control and salience/ventral-attention networks in ABIDE, cognitive-control and default-mode domains in HCP) minus that over unimodal regions (visual and somatomotor networks, and auditory, sensorimotor and visual domains), as the mean difference over subjects divided by its standard deviation. It was +0.02 to +0.47 under the field’s pipelines and +0.53 after the correction in ABIDE. In HCP it was −0.56 under the high-pass, −0.23 to +0.12 under the other pipelines and +0.29 after the correction. The age effect is the partial Pearson correlation between age and the subject’s log median cortical ACW-50 with site, sex, diagnosis and mean framewise displacement as covariates. It was computed again with the subject’s median noise share over cortical parcels added, with bootstrap percentile intervals (1,000 resamples) (Fig. 2l). Mediation by the noise share (Supplementary Fig. 6) used the same covariates. The indirect effect is the product of the age-to-noise-share and noise-share-to-timescale coefficients on covariate-residualized variables, with percentile bootstrap intervals over subjects (5,000 resamples). The diagnosis effect (Supplementary Fig. 7) is Cohen’s d, the coefficient of diagnosis on the same log ACW-50 divided by the residual standard deviation, with age, sex, mean framewise displacement and site as covariates and again with the noise share added. Mean framewise displacement and the noise share were compared between the groups with age, sex and site as covariates, and the share again with motion added. Intervals are percentile bootstraps over subjects resampled within each site and diagnosis (2,000 resamples).

#### Robustness

For Supplementary Fig. 5 the global signal (mean over parcels) was regressed^72^ from each ABIDE record before the correction. HCP was not used because ICA components have no comparable global signal. For Supplementary Fig. 4 the rsHRF toolbox (resting-state hemodynamic response function, version 1.7.0, default settings)^31,32^ estimated each region’s HRF from pseudo-events in the 0.01–0.08 Hz signal and deconvolved that band-passed signal by Wiener deconvolution, as the toolbox does. ACW-50 was read after a 0.01 Hz high-pass and scored with the same maps, splits and spins, and in a simulation of the same design (400-s records, 12 decay times, 40 realizations) at repetition times of 2 and 0.72 s and noise shares of 0.2 and 0.5. As a hemodynamic control, the per-region HRFs rsHRF estimated were summarized as time-to-peak, width and fixed point (ACW-50 of white input through the HRF). Their group maps were tested against the gradient and regressed out of the corrected map before the spin test. In ABIDE only the fixed-point map varies across parcels, so only it was tested there. Exact autocorrelations of a flat neural timescale through double-gamma HRFs whose peaks differ by 0–3 s bounded the map contrast the HRF alone can make, at repetition times of 2 and 0.72 s. Both simulations sample the 0.72-s case at 0.7 s, on their 0.1-s grid.

### 4.11. EEG: dataset and preprocessing

#### Dataset

We used the resting-state EEG of the Dortmund Vital Study (OpenNeuro ds005385)^34^, with 608 adults aged 20–70 years (376 female) recorded on a 64-channel actiCAP with a BrainAmp DC amplifier at 1,000 Hz (hardware band DC–250 Hz, no software filter, FCz reference). Runs last 184 s, with eyes closed and eyes open before and after a 2-h test battery in session 1, and a second session about five years later for 208 participants. The session-1 runs before the battery carry every analysis. The eyes-closed run after it is the same-day repeat and the session-2 run the five-year repeat.

#### Preprocessing

Runs were processed identically up to the filter. Channels were re-referenced to the common average, and ocular artifacts were removed by independent component analysis (FastICA, 25 components, fitted on a 1–100 Hz copy at 250 Hz)^73^, excluding the components that correlated with the frontal-pole channels Fp1 and Fp2 (z > 3). Removing muscle components as well changed no state or age conclusion but raised the exponent at the temporal edges, where muscle flattens the spectrum (Supplementary Fig. 10c). The eyes-closed effect was also computed on the uncleaned recordings (Supplementary Fig. 10). Each run was filtered once per published setting (zero-phase second-order Butterworth), 5 s were dropped at both ends and the rest cut into 10-s segments. Segments whose mean log channel variance after the 0.5 Hz high-pass exceeded the median by more than three scaled median absolute deviations were rejected. Autocorrelations were computed per segment to 1.2 s and the median over retained segments taken, separately over odd and even segments for the split half. Spectra are Welch estimates^74^ (5,000-sample windows) of the retained segments after the 0.5 Hz high-pass. Where a readout needs the unfiltered spectrum, that high-pass’s known power transfer was divided out, floored at 5%.

### 4.11. EEG: pipelines, background model and readouts

#### Pipelines

The ten settings are the band-passes 0.5–90, 0.3–45, 0.5–50, 1–50, 1.3–50, 1–45, 0.5–40 and 1–40 Hz of published timescale studies^9,35-41^ and high-passes at 0.5 and 1 Hz with no low-pass, the second as applied to task EEG^75^. ACW-50 was read from each setting’s median autocorrelation per channel, and subject values are medians over channels. Fixed points are the ACW-50 of white and 1/*f*^β^ noise through the same filter at the segment length.

#### Background model

A single power law and a knee model (specparam 2.0.0rc7^5^, fixed and knee modes, peaks fitted in both with widths of 1–8 Hz and up to four peaks) were fitted to every channel spectrum over 2–40 Hz and compared by the Bayesian information criterion^76^ on the log-power residual, *n* ln(SSE/*n*) + *k* ln *n* with *k* the number of aperiodic parameters plus three per peak. The knee counted as better when its BIC was lower by more than 10 and as valid only when its bend fell inside the fitted range (Fig. 3b), with fit windows of 1–30, 1–40, 1–45 and 3–40 Hz as controls (Supplementary Fig. 15). A genuine bend belongs to the recording site, whereas a rhythm varies with state. Every eyes-closed spectrum in which the knee won was therefore refitted on the same channel in the same-day repeat and in the eyes-open recording, and the knee counted as persisting when it still won by the same margin with its bend within 2 Hz. Margins of 2–20 and tolerances of 1–4 Hz were all tested (Supplementary Fig. 8).

#### Decomposition (Fig. 3c)

Each channel’s cohort-mean spectrum, with the drift high-pass divided out, was modeled as a power law *f*^−*β*^ plus a Lorentzian^77^ at the channel’s alpha frequency with half-width γ = 1/(2πτ_α_) set by its measured damping time plus a flat floor, with the three non-negative amplitudes fitted over 0.5–240 Hz. Each component and their sums were passed through every setting’s power transfer, converted to autocorrelations and read as ACW-50. Supplementary Fig. 16 adds a beta Lorentzian.

#### Corrected readouts

The 1/f exponent is the negative slope of a line fitted to log power against log frequency over 2–40 Hz on 200 log-spaced frequencies, excluding the alpha (7–14 Hz) and beta (17–24 Hz) bands. It is reported on each setting’s filtered spectrum and with that setting’s power transfer divided out (Fig. 3d). For alpha’s damping time the fitted 1/f is passed through the setting’s filter and its autocorrelation, scaled by its share of the filtered variance, is subtracted from the observed one (Eq. (7) without the division, which a shape fit does not need). The damped cosine

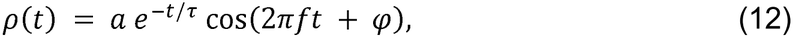

with amplitude *a*, damping time τ, frequency *f* and phase φ, is then fitted to lags 1–500 ms with *f* within ±1.5 Hz of the channel’s alpha peak (the maximum of the 1/f-flattened spectrum in 6–14 Hz), keeping fits with *R*^2^> 0.5 (Fig. 3e). The knee timescale of Fig. 3f is the specparam knee model’s 1/(2π*k*^1/*χ*^), with *k* the fitted knee parameter and *χ* the exponent, over 2–40 Hz, without the validity screen. Relative alpha power is the share of 2–40 Hz power in 8–13 Hz.

#### State, age and reliability

The eyes-closed effect is the median over subjects of each subject’s eyes-closed to eyes-open ratio (Wilcoxon signed-rank test on the log ratio, channel maps by paired t-test). Age effects are Spearman correlations with age and partial Spearman correlations on ranks with alpha power and exponent held fixed (alpha power alone for the exponent), with bootstrap intervals (1,000 resamples). Map reliability is the Spearman correlation between a subject’s channel maps from odd and even segments, from the two same-day eyes-closed runs, and from the two sessions, as medians over subjects (Fig. 3j).

#### Fixed-damping injection (Fig. 3h)

A synthetic 10-Hz rhythm with a fixed 300-ms damping time (second-order autoregressive) was added to the eight posterior channels of the 80 eyes-open recordings with the weakest alpha, at 13 strengths from 0 to 2.4 times the channel variance, spanning the real change from eyes open to eyes closed. Each hybrid record went through the full pipeline above. Only the rhythm’s strength varies, so a readout that changes is reading strength. Each readout was interpolated in log strength between the cohort’s median eyes-open and eyes-closed strengths, using strengths above 0.005. Recordings whose added rhythm did not span both were dropped, leaving 27–40 of the 80. The injection was repeated at 100, 150 and 300 ms damping in every eyes-open recording with alpha weaker than the cohort median (Supplementary Fig. 11a).

#### Strength-matched comparison (Supplementary Fig. 11b, c)

Alpha strength (one minus the background share) and alpha damping were read on the eight posterior channels of every first-session recording. Within the strength range both states share (5th percentile with eyes closed to 95th percentile with eyes open), log damping was regressed on state and a cubic in log strength, with 95% intervals from 1,000 subject-clustered bootstrap resamples. The ratio was also read in five equal-count strength bins.

#### Comparison with specparam and IRASA (Supplementary Fig. 9)

On the eight posterior channels, specparam (2–40 Hz, peak widths 0.5–12 Hz, up to six peaks) supplied the exponent in fixed and knee modes and the alpha peak’s width, converted to a damping time as 1/(π × full width at half maximum). Irregular-resampling auto-spectral analysis (IRASA)^42^, with factors 1.1–1.95 in steps of 0.05, supplied the fractal exponent and an oscillatory residual read with the same damped-cosine fit as ours. Ground truth used 184-s synthetic records with a 10-Hz alpha of known damping (100– 400 ms, shares 0.05–0.30 on the first background and 0.15 on the others) on four backgrounds. These were a single power law (exponent 1 or 1.5), a 1/f flattening into a white floor at 30 Hz, and Lorentzian backgrounds with knees at 10 and at 4 Hz^5,7^. Each record carried 2% white noise, was passed through the ten settings and was read as the data. Supplementary Fig. 12 relates the corrected damping and exponent maps with scalp position, high-frequency share (70–240 Hz) and alpha strength held fixed by partial Spearman correlation and injects a 200-ms rhythm into each channel’s real 1/f background.

### 4.13. Calcium imaging: dataset and preprocessing

#### Dataset

We used the ground-truth recordings of the CASCADE database^43,44^, mouse visual cortex neurons imaged with two-photon calcium indicators while their spikes were recorded by cell-attached electrophysiology. They comprise OGB-1 (DS01 and DS02, 8–16 Hz), GCaMP6f (DS09) and GCaMP6s (DS14–DS16) at 59–60 Hz, jGCaMP7f, 8f, 8m and 8s (DS29–DS32) at 110–128 Hz, and GCaMP5k (DS17, 50 Hz), jRCaMP1a (DS20, 15 Hz) and XCaMPgf (DS28, 122 Hz). These are the excitatory mouse visual cortex sets of the database in which the indicator can be observed. An indicator’s transient can only lengthen the spikes’ timescale, so a set entered only if its raw ΔF/F read longer than its spikes (Table 1). The comparison is the median over neurons of the ratio of their timescales, both read with Eq. (11) at 0.2-s bins, the finest every frame rate allows. jRGECO1a (DS21) and the four Allen Institute sets of transgenic GCaMP6f and GCaMP6s mice (DS10–DS13)^78^ did not pass (0.95×, 0.58× and 0.60×). In the Allen cells this is not the neuropil subtraction they were released with. Before it, the same sets read 0.61× and 0.67×, and on the 56 cells readable both ways the subtraction shortened the deconvolved timescale only slightly, from 0.58× to 0.53× the spikes’ (Wilcoxon p = 0.001). With every set included, raw ΔF/F read 2.45× and deconvolved events 0.85× the spikes’ timescale at 50-ms bins (222 readable neurons). In the excluded sets alone, deconvolved events read 0.58×, so their fluorescence tracks the recorded spikes less closely. A recording entered if it held at least 60 spikes, at least 30 s and a finite trace, which left 468 recordings of 183 neurons. Each database file holds one neuron, often recorded several times, so every statistic is computed per neuron as the median over its recordings.

**Table 1.** Calcium ground-truth sets. Spike and raw ΔF/F timescales per neuron, read with Eq. (11) at 0.2-s bins; a set entered if its median raw ΔF/F ÷ spike timescale exceeded 1, as an indicator’s transient must make it. The Allen Institute rows before neuropil subtraction show the same cells as released.

| **Indicator** | **Set** | **Frame rate (Hz)** | **Neurons** | **Spike timescale (s)** | **Raw ΔF/F ÷ spikes, median (IQR)** | **Entered** |
|---|---|---|---|---|---|---|
| jGCaMP8f | DS30 | 110–122 | 25 | 0.89 | 1.92 (1.31–2.43) | yes |
| jGCaMP8m | DS31 | 120–122 | 33 | 0.55 | 1.71 (1.51–3.01) | yes |
| XCaMPgf | DS28 | 122 | 5 | 0.78 | 1.12 (1.07–1.65) | yes |
| jGCaMP7f | DS29 | 122–128 | 16 | 0.56 | 1.90 (1.34–2.62) | yes |
| GCaMP6f | DS09 | 60 | 11 | 0.28 | 2.57 (2.10–4.29) | yes |
| jGCaMP8s | DS32 | 120–122 | 31 | 0.53 | 2.27 (1.68–3.03) | yes |
| GCaMP5k | DS17 | 50 | 8 | 0.45 | 2.12 (2.05–2.18) | yes |
| jRCaMP1a | DS20 | 15 | 6 | 0.62 | 3.40 (2.32–4.28) | yes |
| GCaMP6s | DS14–DS16 | 59–60 | 22 | 0.89 | 3.23 (2.27–4.23) | yes |
| OGB-1 | DS01, DS02 | 8–16 | 26 | 0.50 | 1.98 (1.26–3.26) | yes |
| jRGECO1a | DS21 | 30 | 10 | 0.85 | 0.95 (0.74–1.85) | no |
| GCaMP6f, Allen | DS10, DS11 | 158–180 | 43 | 1.57 | 0.58 (0.35–0.78) | no |
| GCaMP6s, Allen | DS12, DS13 | 118–158 | 30 | 1.28 | 0.60 (0.34–0.88) | no |
| GCaMP6f, Allen, before neuropil subtraction | DS10, DS11 | 158–180 | 44 | 1.61 | 0.61 (0.34–0.78) | — |
| GCaMP6s, Allen, before neuropil subtraction | DS12, DS13 | 118–158 | 30 | 1.28 | 0.67 (0.38–0.92) | — |

#### Preprocessing

ΔF/F was linearly detrended, and spikes were counted per frame. The noise standard deviation of each trace was estimated by the standard method, from the Welch spectrum at normalized frequencies 0.25–0.5^79^. A recording’s single-spike kernel, used for the indicator-only control, is the exponential decay (80 log-spaced values, 0.02–3 s) whose convolution with the recorded spikes correlates best with ΔF/F.

### 4.11. Calcium imaging: pipelines and readouts

The published protocol deconvolves with OASIS^45,79^, using a first-order autoregressive kernel estimated from the trace by the Yule–Walker equations on autocovariance lags 1–5 (times 0.99), no sparsity penalty and events smaller than the noise standard deviation set to zero. It then smooths the events with a Gaussian of 0.1-s standard deviation and reads ACW-50^4^. Our readout reads the unsmoothed events with Eq. (11) at 50-ms bins, and the spikes read the same way give the truth. In Fig. 4d, events smoothed at 0.1–1 s are also read this way. Of the 183 neurons, 145 resolve a spike timescale at 50-ms bins and enter the per-neuron comparison. Of the 38 that do not, 32 belong to the slowest-sampled sets, OGB-1 (8–16 Hz) and jRCaMP1a (15 Hz), whose frame rate gives no 50-ms bin, and 6 are faster-sampled neurons with no resolvable 50-ms timescale. The readable and excluded neurons have nearly the same firing rate (median 0.87 against 0.82 Hz), and the excluded ones are not the shorter recordings (median 320 against 160 s). The readout therefore generalizes to neurons imaged fast enough to resolve the bin, not to a subset selected by activity. The indicator-alone control (Fig. 4b) is the spike train shuffled in time, convolved with the spike-fitted kernel, scaled to ΔF/F and given white noise at the recording’s level. The smoothing fixed point is the shuffled train or events through the 0.1-s Gaussian. The readout control passes shuffled spikes through the indicator’s single-spike kernel, measured from its isolated spikes, then noise and OASIS before Eq. (11), and should read 0. Rank agreement is the Spearman correlation between a pipeline’s neuron timescales and the spikes’ within each indicator. Split-half reliability is the Spearman correlation across neurons between the first and second halves of the recordings, with the split-half of the spike-fitted kernel as the observation kernel’s own reliability. Supplementary Fig. 13 repeats Fig. 4d–f at 0.1, 0.2 and 0.5-s bins.

#### Comparison with CASCADE (Supplementary Fig. 14)

CASCADE^43,44^ was retrained so that no model saw the neurons it was scored on, with each jGCaMP set and OGB-1 (DS01) held out singly and the four GCaMP6 sets together. Training used one model per noise level (levels 1 and 2 at 120 Hz, level 1 otherwise), the repository’s architecture, optimizer and noise-matched resampling, at most 2 million training windows and 10 epochs, with training traces resampled to the held-out frame rate. The retrained models were checked against the public ensembles on the same neurons. Inferred spike probabilities were read with the published protocol and with Eq. (11). A further variant deconvolves with fixed literature kernels^12^ of 0.7 s for GCaMP6f, 2 s for GCaMP6s and 1.25 s for OGB-1, GCaMP5k and jRCaMP1a. The newer indicators were assigned by their decay times^80–82^ (0.7 s for jGCaMP7f, 8f and 8m, 1.25 s for jGCaMP8s and XCaMPgf). All pipelines were scored on the 122 neurons of the GCaMP6 and jGCaMP7/8 sets that every pipeline could read. Recordings noisier than the retrained noise levels (26 of 430) were left out. OGB-1 was excluded there because its frame rate gives no 50-ms readout.

### 4.15. Statistics

Correlations are Spearman’s ρ unless stated. Age effects are partial Pearson correlations on log timescales in fMRI and partial Spearman correlations on ranks in EEG. Confidence intervals are percentile bootstraps^83^ over subjects (2,000 resamples for the Fig. 2 statistics, 1,000 for age effects). Replication and reliability statistics are medians over subjects or over 200 random splits with their 2.5th–97.5th percentiles. Spatial alignment was tested against 1,000 spin permutations, and all tests are two-sided. No data were excluded other than as stated above.

## 5. DECLARATION OF COMPETING INTEREST

None.

## 6. AUTHORS

**Sir-Lord Wiafe:** Conceptualization, Formal analysis, Methodology, Visualization, Writing –original draft. **Vince Calhoun:** Funding acquisition, Supervision, Writing – review & editing.

## 7. DATA & CODE AVAILABILITY STATEMENT

All data analyzed here are public. ABIDE I, as preprocessed by the Preprocessed Connectomes Project, is available at http://preprocessed-connectomes-project.org/abide/. The Human Connectome Project S1200 data are available at https://www.humanconnectome.org/study/hcp-young-adult under its open-access data use terms. The Dortmund Vital Study EEG is available on OpenNeuro (ds005385, https://openneuro.org/datasets/ds005385). The CASCADE ground-truth recordings are available at https://github.com/HelmchenLabSoftware/Cascade. Analysis code is available at https://github.com/Sirlord-Sen/brain-dynamics-measurement-chain. During peer review it is provided as a file with the submission.

## 8. ACKNOWLEDGMENT.

This work was supported by the National Institutes of Health (NIH) grant (R01MH123610) and the National Science Foundation (NSF) grant #2112455.

## Notes

### Competing Interest Statement

The authors have declared no competing interest.

