## supplementary material for "How the measurement chain shapes estimates of brain dynamics"

**Contents**

Supplementary Fig. 1	Every timescale readout summarizes the same pole

Supplementary Fig. 2	The chain shifts other dynamical readouts in the same way

Supplementary Fig. 3	Where the background band starts

Supplementary Fig. 4	rsHRF deconvolution against the correction, and the HRF’s own maps

Supplementary Fig. 5	The correction with and without global signal regression

Supplementary Fig. 6	The white-noise share mediates the fMRI age effect

Supplementary Fig. 7	Autism against controls in ABIDE

Supplementary Fig. 8	Knees under the rhythms come and go with the rhythms

Supplementary Fig. 9	The EEG readouts beside ACW-50, specparam and IRASA

Supplementary Fig. 10	What artifact removal does to the EEG readouts

Supplementary Fig. 11	Alpha’s damping lengthens with the eyes closed beyond what its strength explains

Supplementary Fig. 12	The two corrected EEG maps share scalp position, not a readout

Supplementary Fig. 13	Figure 4d–f at every bin width

Supplementary Fig. 14	The calcium readout against the field’s remedies

Supplementary Fig. 15	The 1/f fit window does not change the EEG conclusions

Supplementary Fig. 16	Beta as a second rhythm

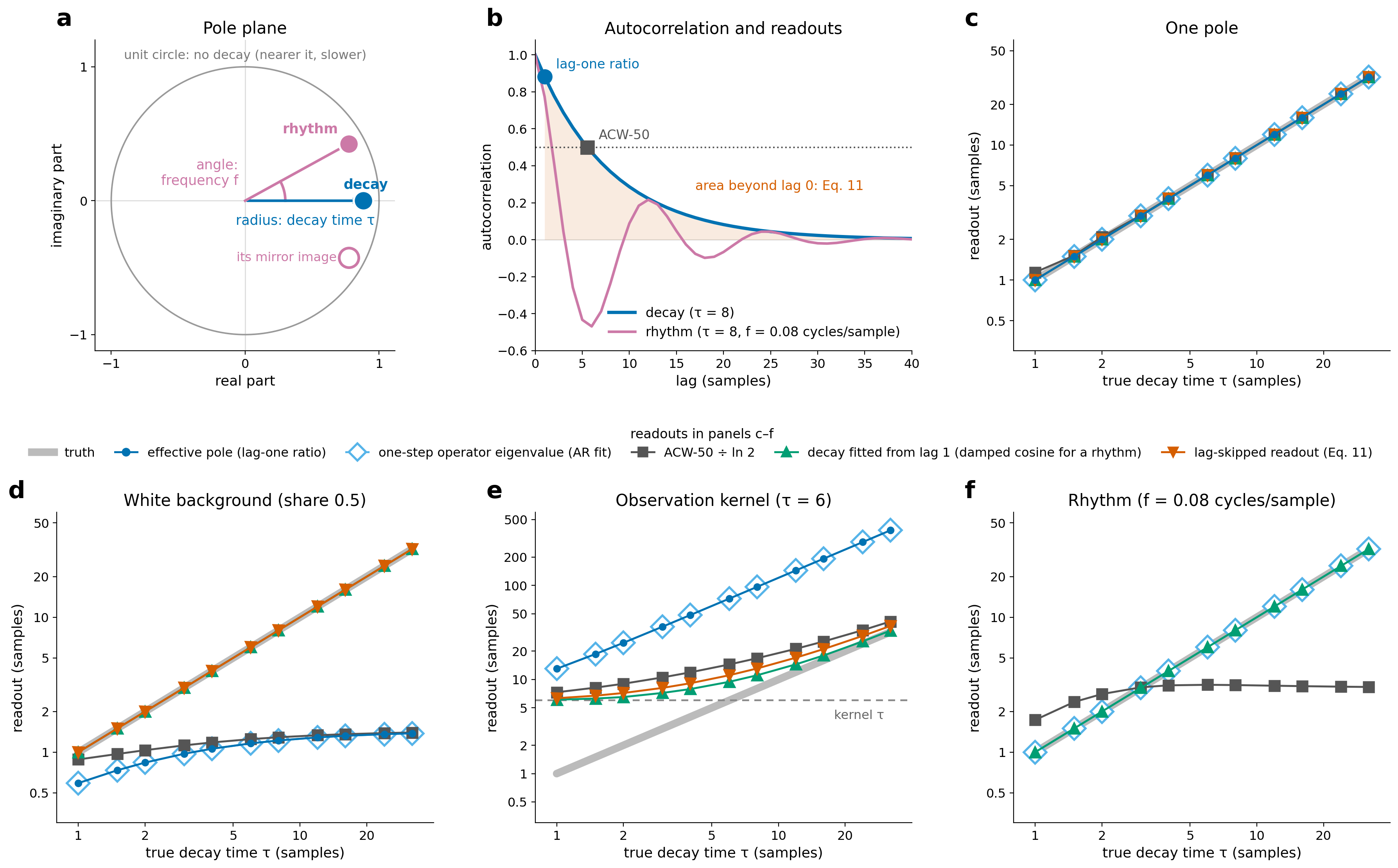

**Supplementary Fig. 1 | Every timescale readout summarizes the same pole.**

***(a)*** *A pole on the complex plane sets a process’s dynamics: its radius sets the decay time τ and its angle the frequency f. A pure decay lies on the positive real axis and a rhythm is a conjugate pair off it; poles nearer the unit circle decay more slowly.* ***(b)*** *The autocorrelations those poles generate, a decay of τ = 8 samples alone and as a rhythm at f = 0.08 cycles per sample, and where each readout reads them: the lag-one ratio at lag 1, ACW-50 where the autocorrelation first falls to 0.5, and the lag-skipped readout (Eq. 11) from the area beyond lag 0.* ***(c–f)*** *Readouts of the decay time against its true value for a first-order process (1 to 32 samples), computed exactly from the autocorrelation with no data: the effective pole (lag-one ratio), the eigenvalue of a one-step operator fitted to the series, ACW-50 divided by ln 2, a decay fitted from lag 1 (a damped cosine for a rhythm) and the lag-skipped readout (f shows the three that apply to a rhythm). The thick grey line is the truth.* ***(c)*** *For one real pole every readout returns τ.* ***(d)*** *With a white background holding half of the variance, the readouts that use lag 0 (effective pole, operator eigenvalue, ACW-50) saturate near 1.4 samples, the ceiling set by the background’s share, whereas the decay fitted from lag 1 and the lag-skipped readout stay on the truth.* ***(e)*** *Through an observation kernel with a decay time of 6 samples (dashed line), every readout is pulled toward or beyond the kernel’s own decay, the lag-one readouts most, and none returns the truth at short decays.* ***(f)*** *For a rhythm at f = 0.08 cycles per sample, the operator eigenvalue and the damped-cosine fit return the decay, whereas ACW-50 levels off at about a sixth of the period (a quarter after the division by ln 2), because for a rhythm it reads the frequency as well as the decay. Units are samples and cycles per sample throughout.*

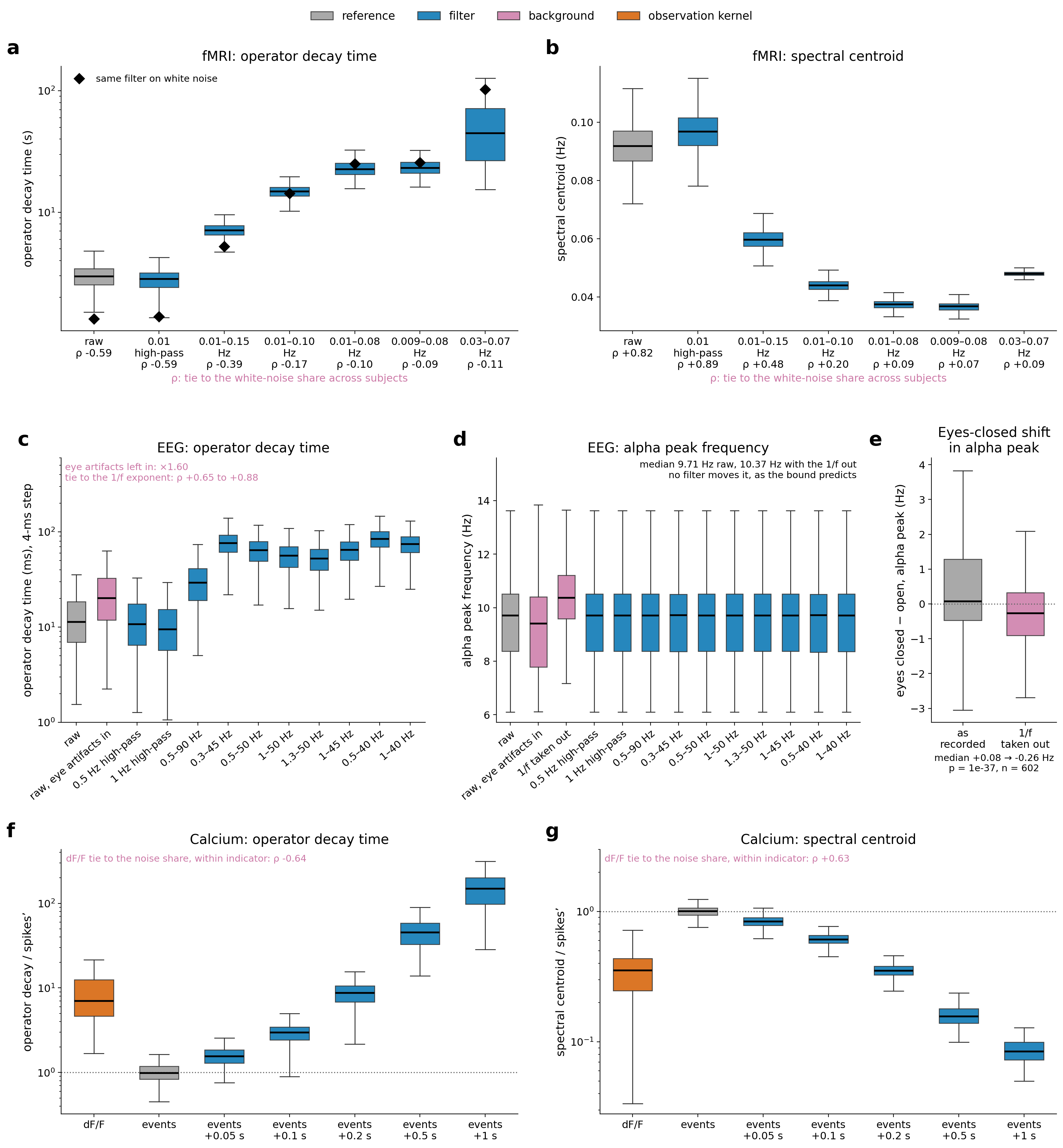

**Supplementary Fig. 2 | The chain shifts other dynamical readouts in the same way.**

*Readouts other than ACW-50, with no correction applied: the decay time of a one-step operator fitted to each series (left column) and where the power sits (right column), the spectral centroid in fMRI and calcium imaging and the alpha peak frequency in EEG. Colors mark the layer each box tests: reference (grey), filter (blue), background (pink) and observation kernel (orange). Boxes are medians and quartiles across subjects or neurons, whiskers 1.5 interquartile ranges.* ***(a, b)*** *ABIDE fMRI (614 subjects) under every published pipeline; ρ under each box is the Spearman correlation across subjects between the readout and the subject’s white-noise share.* ***(a)*** *The band-passes stretch the operator’s decay from about 3 s raw to 7–45 s, following what each filter returns from white noise (black diamonds).* ***(b)*** *The filters move the spectral centroid with them. Without a low-pass, both readouts follow the noise share (ρ −0.59 and +0.82 to +0.89).* ***(c–e)*** *Dortmund EEG, 608 adults, with eyes open in c and d.* ***(c)*** *The ten settings spread the operator’s decay over 9–84 ms; leaving eye artifacts in lengthens it 1.60×, and across subjects it follows the 1/f exponent (ρ +0.65 to +0.88).* ***(d)*** *No filter moves the alpha peak frequency (median 9.71 Hz), as P1 predicts for a narrow-band process, whereas taking the fitted 1/f out shifts it to 10.37 Hz.* ***(e)*** *Eyes closed minus eyes open in alpha peak frequency, as recorded and with the 1/f taken out: the median shift reverses from +0.08 to −0.26 Hz (p = 10⁻³⁷, 602 subjects with both recordings).* ***(f, g)*** *CASCADE calcium imaging, 183 neurons: raw ΔF/F (the observation kernel) and deconvolved events smoothed with Gaussians of 0.05–1 s (the filter), each divided by the same readout of the neuron’s recorded spikes.* ***(f)*** *ΔF/F reads about 7× the spikes’ operator decay and smoothing drives it to about 150×.* ***(g)*** *ΔF/F reads 0.35× the spikes’ spectral centroid and smoothing drives it to 0.08×. Within each indicator both ΔF/F readouts follow the neuron’s noise share (ρ −0.64 and +0.63).*

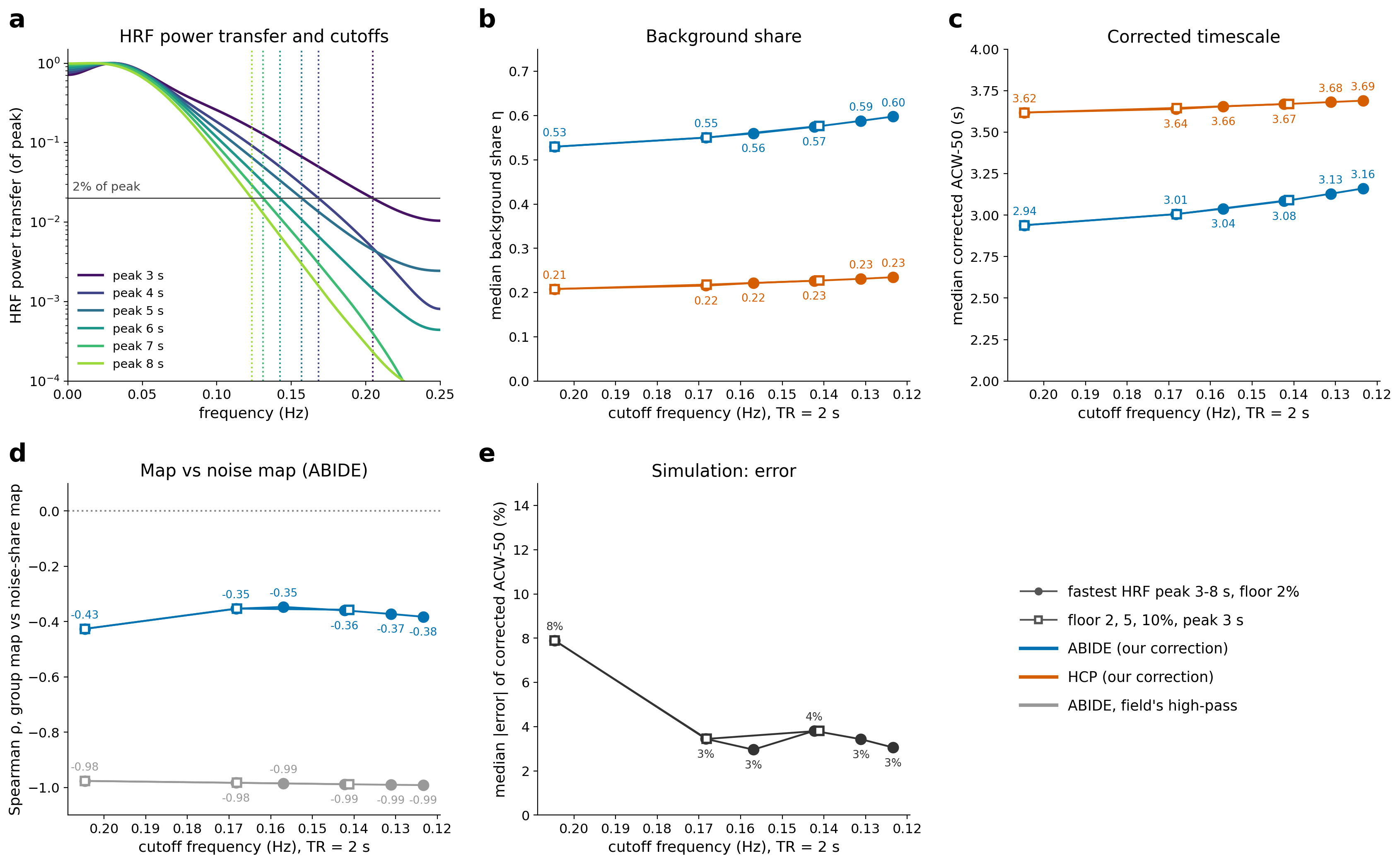

**Supplementary Fig. 3 | Where the background band starts.**

*The white-noise share is read above the frequency where the fastest plausible HRF passes less than 2% of its peak power (0.205 Hz at a 2-s repetition time). A slower HRF or a looser floor moves that cutoff lower; both are swept, and every quantity is plotted against the cutoff it produces at ABIDE’s TR of 2 s. Filled circles: HRFs peaking at 3–8 s at a 2% floor; open squares: floors of 2, 5 and 10% at a 3-s peak.* ***(a)*** *Power transfer of HRFs peaking at 3–8 s, each with its 2% cutoff (dotted lines).* ***(b)*** *Median white-noise share over cortical regions in ABIDE and HCP.* ***(c)*** *Median corrected ACW-50; in ABIDE it moves from 2.94 to 3.16 s across the sweep.* ***(d)*** *Spearman correlation between the corrected group map and the noise-share map in ABIDE (−0.35 to −0.43), beside the field’s high-pass map, which stays at −0.98 to −0.99 whatever the cutoff.* ***(e)*** *Median absolute error of the corrected ACW-50 against ground truth in the simulation of Fig. 2i, 3–8% across the sweep.*

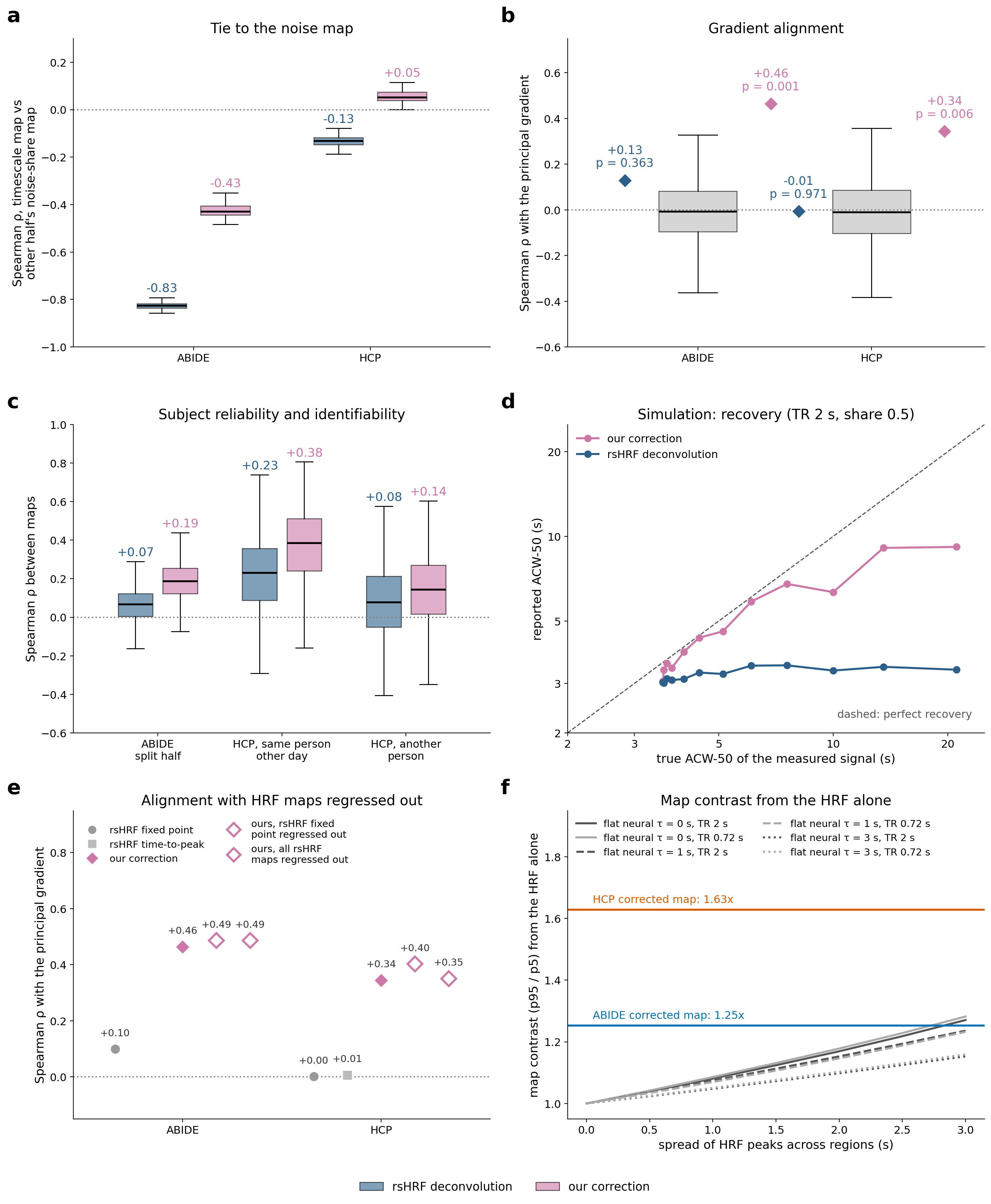

**Supplementary Fig. 4 | rsHRF deconvolution against the correction, and the HRF’s own maps.**

*Timescales after deconvolving the hemodynamic response function (HRF) with the rsHRF toolbox (blue; Methods) against our correction (pink), and the HRF’s own maps as a control.* ***(a)*** *Spearman correlation between the ACW-50 group map of one random half of the subjects and the white-noise-share map of the other half, over 200 splits (boxes: median and quartiles over splits). The deconvolved maps stay tied to the noise map in ABIDE (−0.83); the corrected maps far less (−0.43 and +0.05).* ***(b)*** *Correlation of each group map with the principal gradient against 1,000 spherical rotations of the gradient (grey box: the spin null). Only the corrected maps align beyond the null (ABIDE +0.46, p = 0.001; HCP +0.34, p = 0.006).* ***(c)*** *One value per subject: split-half reliability of the map in ABIDE (over all 392 parcels, hence +0.19 here against +0.13 over the cortical parcels in Fig. 2g), and in HCP the correlation between a person’s two sessions beside the correlation with another person’s map. The correction is more reliable and more specific to the person than deconvolution.* ***(d)*** *Simulation with the HRF in the loop (TR 2 s, noise share 0.5): reported against true ACW-50 of the blurred signal, the dashed line being perfect recovery. The correction follows the truth and falls short only at the longest timescales; deconvolution stays flat near 3 s.* ***(e)*** *The HRF’s own maps as a control for the alignment: the rsHRF fixed point (ACW-50 of white input through each region’s estimated HRF) and time-to-peak maps do not align with the gradient (fixed point +0.10 in ABIDE, where the group time-to-peak map is constant across parcels and cannot be tested; 0.00 and +0.01 in HCP), and regressing them out of the corrected map leaves its alignment intact (+0.49 in ABIDE, +0.40 and +0.35 in HCP).* ***(f)*** *The map contrast (95th/5th percentile ratio) that regional HRF variation alone can make: exact autocorrelations of a flat neural timescale (τ = 0, 1 or 3 s) through double-gamma HRFs whose peaks are spread by 0–3 s across regions, at TR 2 and 0.72 s. Horizontal lines mark the contrast of the corrected maps, 1.63× in HCP and 1.25× in ABIDE.*

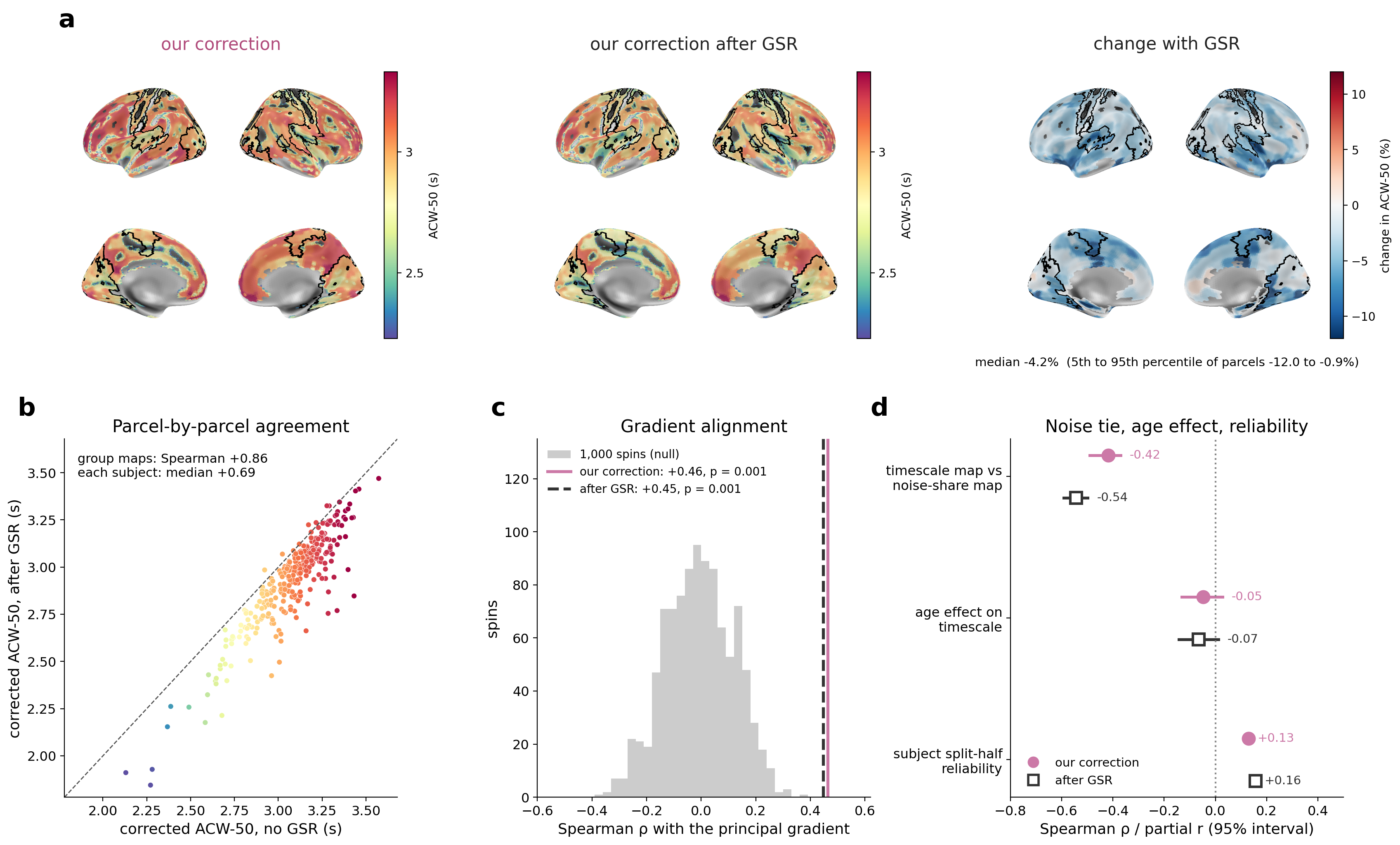

**Supplementary Fig. 5 | The correction with and without global signal regression.**

*Global signal regression (GSR; the mean over parcels regressed from each ABIDE record before the correction) changes none of the conclusions.* ***(a)*** *Corrected group ACW-50 maps without and with GSR, and the change in percent (median −4.2%, 5th to 95th percentile of parcels −12.0 to −0.9%).* ***(b)*** *The two group maps parcel by parcel (Spearman +0.86; within subjects, median +0.69).* ***(c)*** *Alignment with the principal gradient against 1,000 spins: +0.46 without and +0.45 with GSR, both p = 0.001.* ***(d)*** *The tie to the noise-share map of the other subject half (median and 95% range over 200 splits), the age effect (partial r with its 95% bootstrap interval) and subject split-half reliability, without (pink circles) and with (black squares) GSR.*

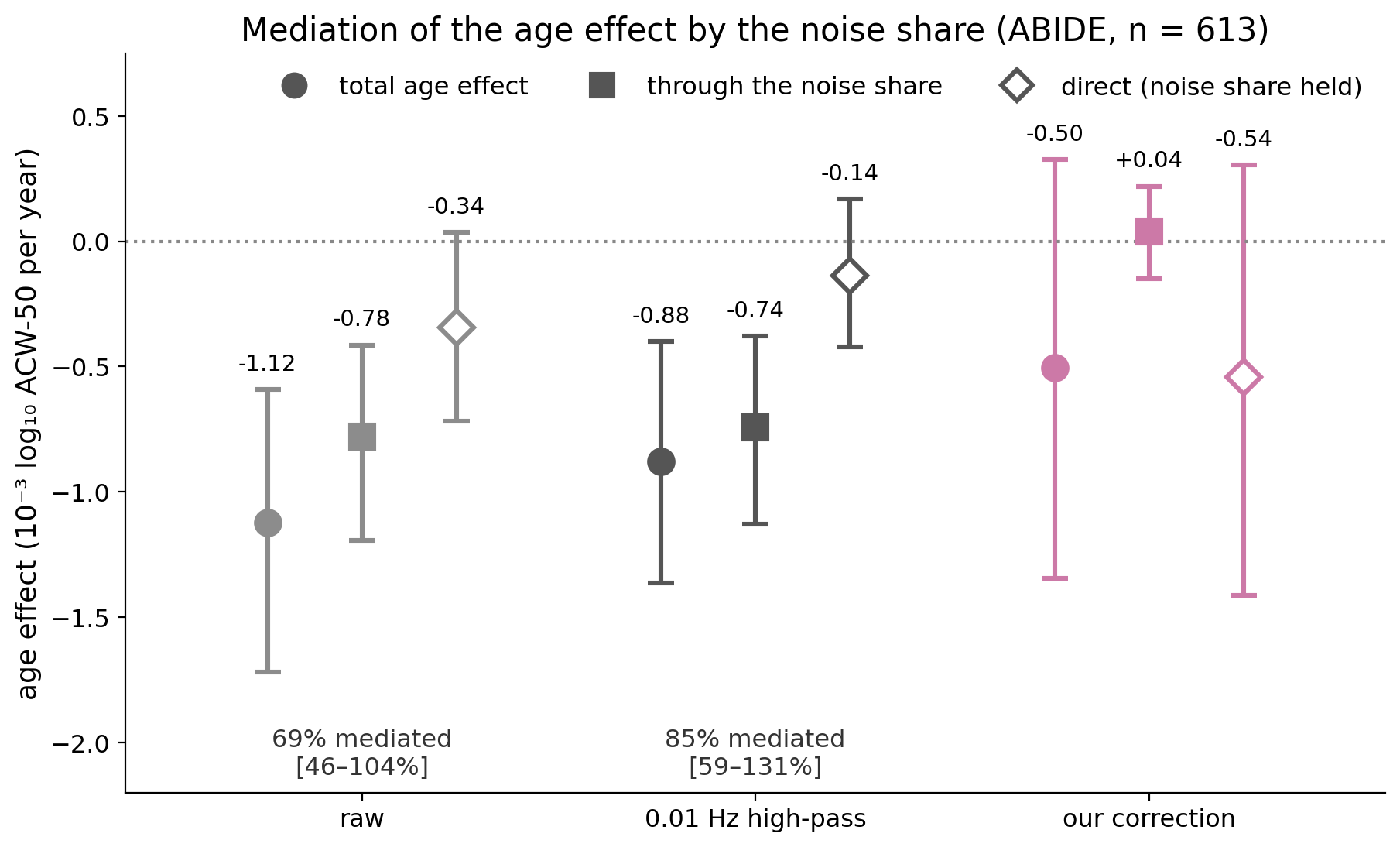

**Supplementary Fig. 6 | The white-noise share mediates the fMRI age effect.**

*For raw, 0.01 Hz high-pass and corrected ACW-50 (log median over cortical parcels per subject; ABIDE, n = 613): the total age effect (circles), the part that runs through the subject’s white-noise share (squares) and the direct effect with the share held (open diamonds), in units of 10⁻³ log₁₀ ACW-50 per year, with site, sex, diagnosis and mean framewise displacement as covariates (Methods). Bars are percentile bootstrap intervals over subjects (5,000 resamples). The noise share mediates 69% [46–104%] of the raw age effect and 85% [59–131%] of the high-pass one. The corrected timescale shows no reliable age effect, and its path through the noise share is +0.04.*

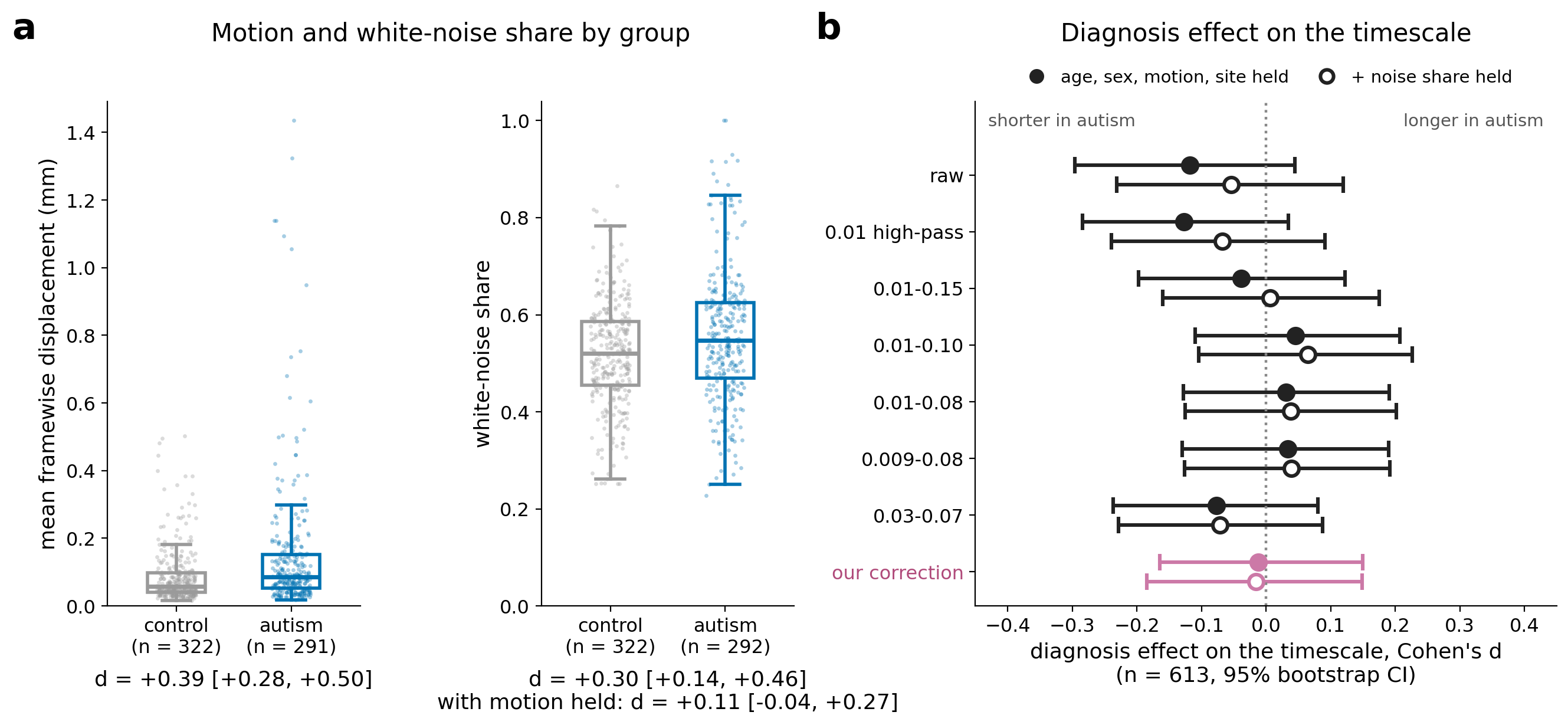

**Supplementary Fig. 7 | Autism against controls in ABIDE.**

***(a)*** *Mean framewise displacement and the white-noise share (median over cortical parcels) per subject by diagnosis; boxes are medians and quartiles, whiskers 1.5 interquartile ranges, dots individual subjects. Under each panel, the diagnosis effect as Cohen’s d with age, sex and site held, and for the share also with motion held, with 95% percentile bootstrap intervals from subjects resampled within each site and diagnosis (2,000 resamples). Autism carries more motion (d = +0.39) and a higher noise share (+0.30), mostly through that motion (+0.11 with motion held).* ***(b)*** *The diagnosis effect on the log median cortical ACW-50 under every pipeline and under our correction, with age, sex, motion and site held (filled) and with the subject’s noise share also held (open), n = 613. No pipeline, ours included, shows a timescale difference between the groups.*

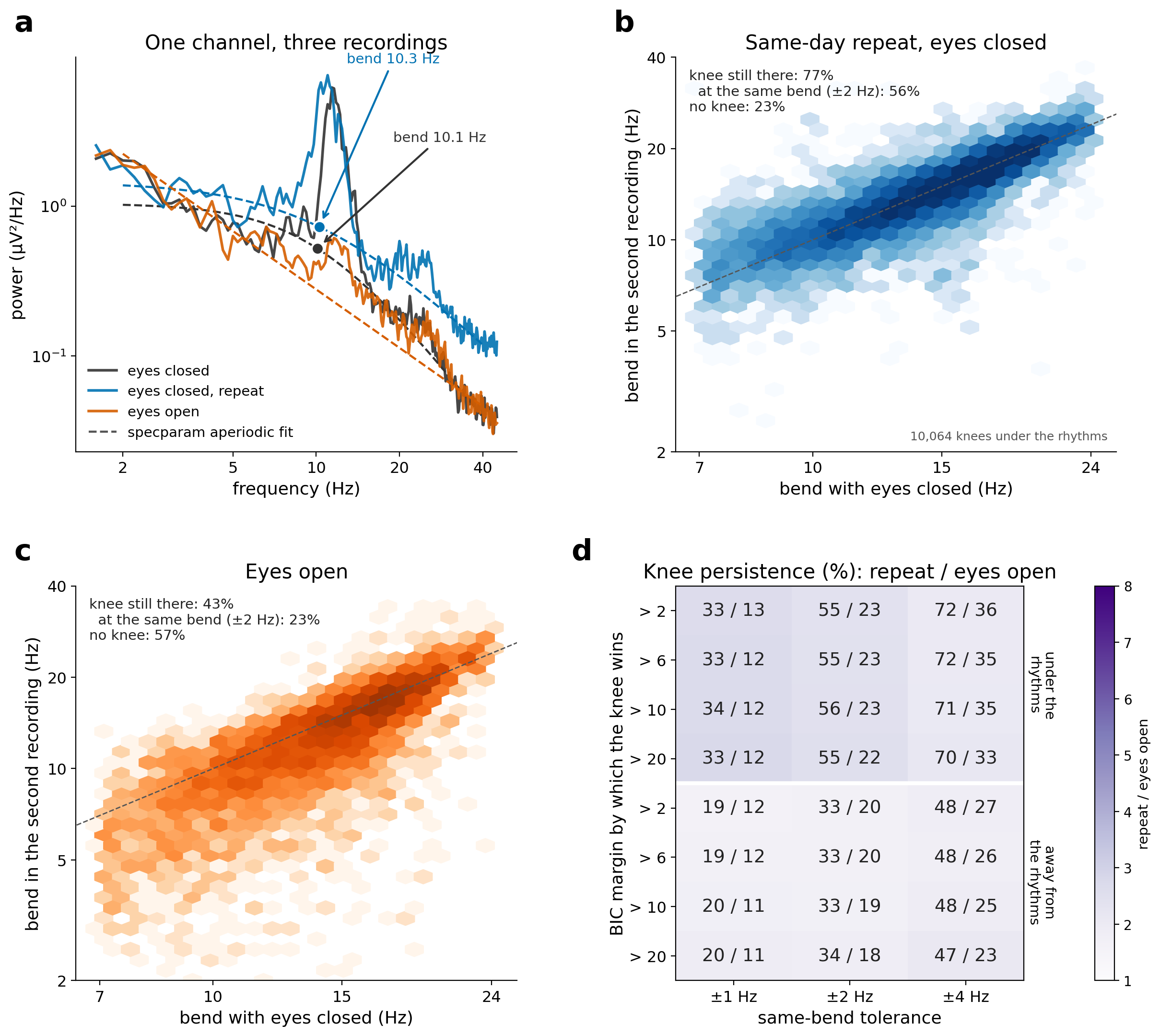

**Supplementary Fig. 8 | Knees under the rhythms come and go with the rhythms.**

***(a)*** *One posterior channel in three recordings of the same person, eyes closed, the same-day repeat and eyes open, with the specparam aperiodic fit over 2–40 Hz (dashed). The knee sits on alpha with the eyes closed (bend 10.1 Hz), returns in the repeat (10.3 Hz) and goes with alpha when the eyes open, where a single power law wins.* ***(b, c)*** *Eyes-closed knees that won with a valid bend under the rhythms (7–24 Hz; 10,064 channel spectra). For those that won again, the bend in the same-day repeat (b) and with eyes open (c) is plotted against the first bend, as hexagonal bin counts on log axes with the identity dashed. In the repeat 77% of the knees are still there, 56% at the same bend (±2 Hz); with the eyes open 43% remain, 23% at the same bend, and 57% have no knee.* ***(d)*** *Knee persistence in the repeat / with eyes open, in percent, for knees under and away from the rhythms, across the BIC margin by which the knee had to win and the same-bend tolerance, colored by their ratio. Knees under the rhythms vanish with the eyes open far more often than in the repeat, whichever margin or tolerance is used.*

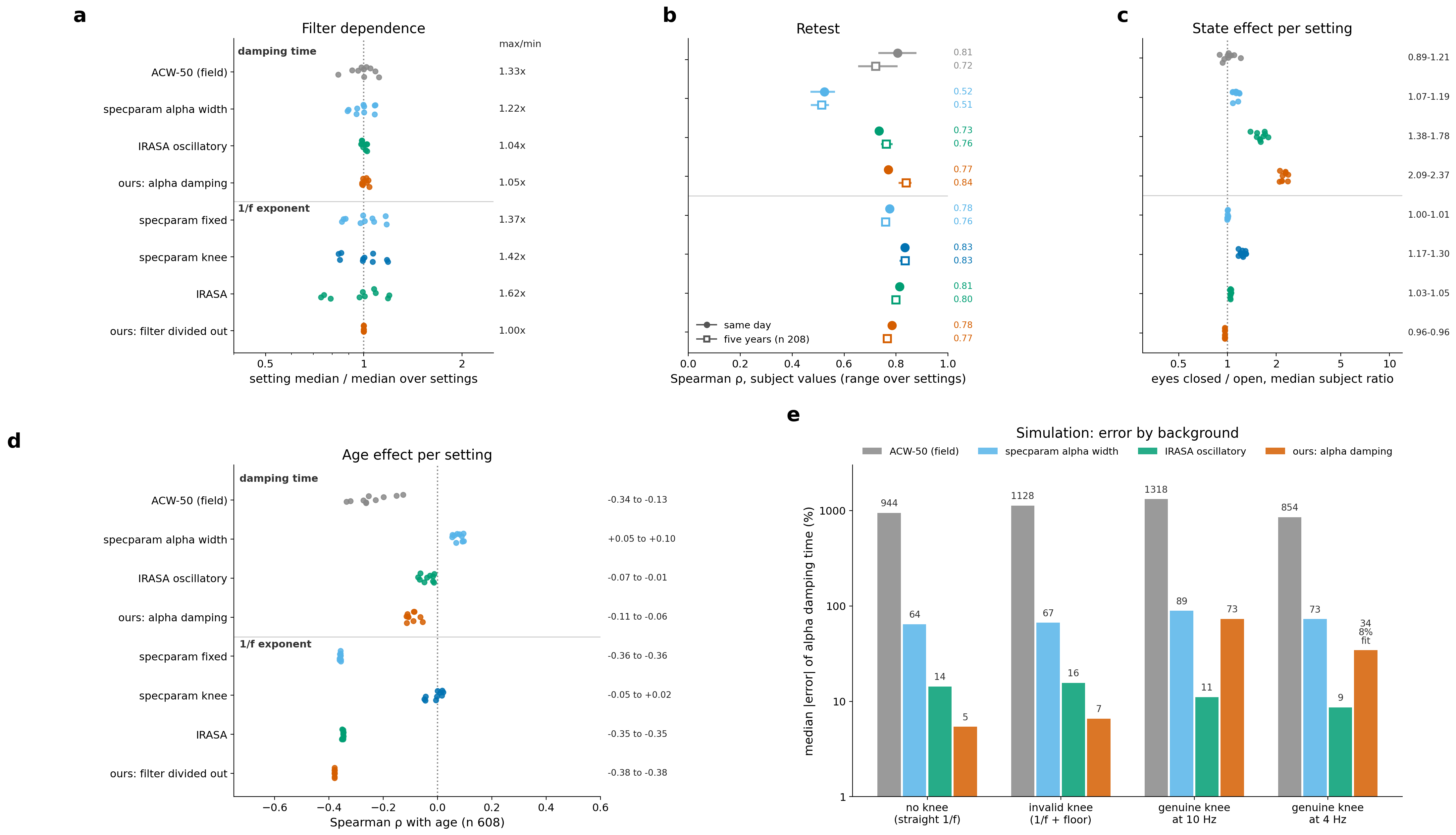

**Supplementary Fig. 9 | The EEG readouts beside ACW-50, specparam and IRASA.**

*Our two readouts, alpha damping and the 1/f exponent with the filter divided out (orange), beside the field’s ACW-50 and the readouts of specparam and IRASA, on the eight posterior channels (Methods). Damping-time readouts: ACW-50, the damping time implied by the specparam alpha peak width, and a damped-cosine fit to IRASA’s oscillatory residual. Exponent readouts: specparam in fixed and knee modes and IRASA’s fractal exponent.* ***(a)*** *Each readout’s median under the ten filter settings relative to its median over settings, with the max/min ratio at right: ours vary 1.05× and 1.00× across filters.* ***(b)*** *Retest of subject values, median and range over settings, on the same day (filled) and five years apart (open, n = 208).* ***(c)*** *The eyes-closed to eyes-open ratio per setting, median over subjects.* ***(d)*** *Spearman correlation with age per setting (n = 608).* ***(e)*** *Simulation with known alpha damping (100–400 ms; alpha shares of 0.05–0.30 on the single power law and 0.15 on the others) on four backgrounds: a single power law (no knee), a 1/f flattening into a white floor (fitted as an invalid knee), and Lorentzians with genuine knees at 10 Hz and at 4 Hz. Bars are the median absolute error of each damping readout in percent (log scale), with the share of records that yielded a fit where it fell below half. Our readout is most accurate on the backgrounds the data show (no knee, invalid knee) and IRASA where a genuine knee exists.*

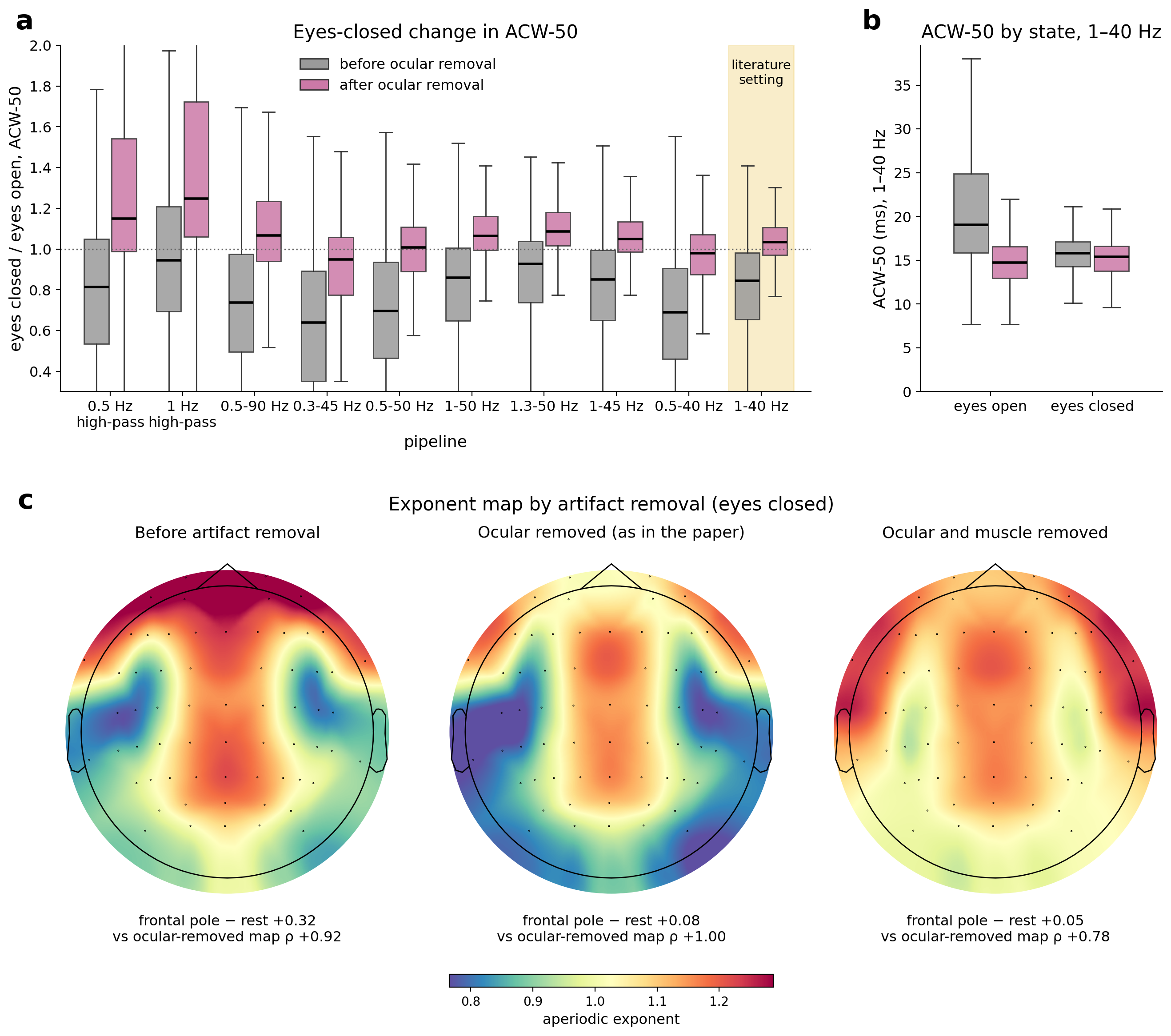

**Supplementary Fig. 10 | What artifact removal does to the EEG readouts.**

***(a)*** *The eyes-closed to eyes-open ratio of ACW-50 per subject (608 subjects) under each of the ten pipelines, before (grey) and after (pink) ocular artifact removal; boxes are medians and quartiles, whiskers 1.5 interquartile ranges. The literature setting (1–40 Hz) is shaded. Before removal the ratio sits below 1 under every pipeline, the reported shortening; after removal it sits near or above 1 (0.95–1.25×).* ***(b)*** *ACW-50 by state at 1–40 Hz, before and after removal: blinks lengthen the eyes-open value, and removal brings it back to the eyes-closed level.* ***(c)*** *The eyes-closed 1/f exponent map (608 subjects, one color scale) with no artifact removal, with ocular removal (the paper’s preprocessing) and with ocular and muscle removal. Under each map, the frontal-pole excess over the remaining channels and the map’s Spearman correlation with the ocular-removed map. Ocular removal takes the frontal excess out; muscle removal raises the exponent most at the temporal edges, where muscle flattens the spectrum.*

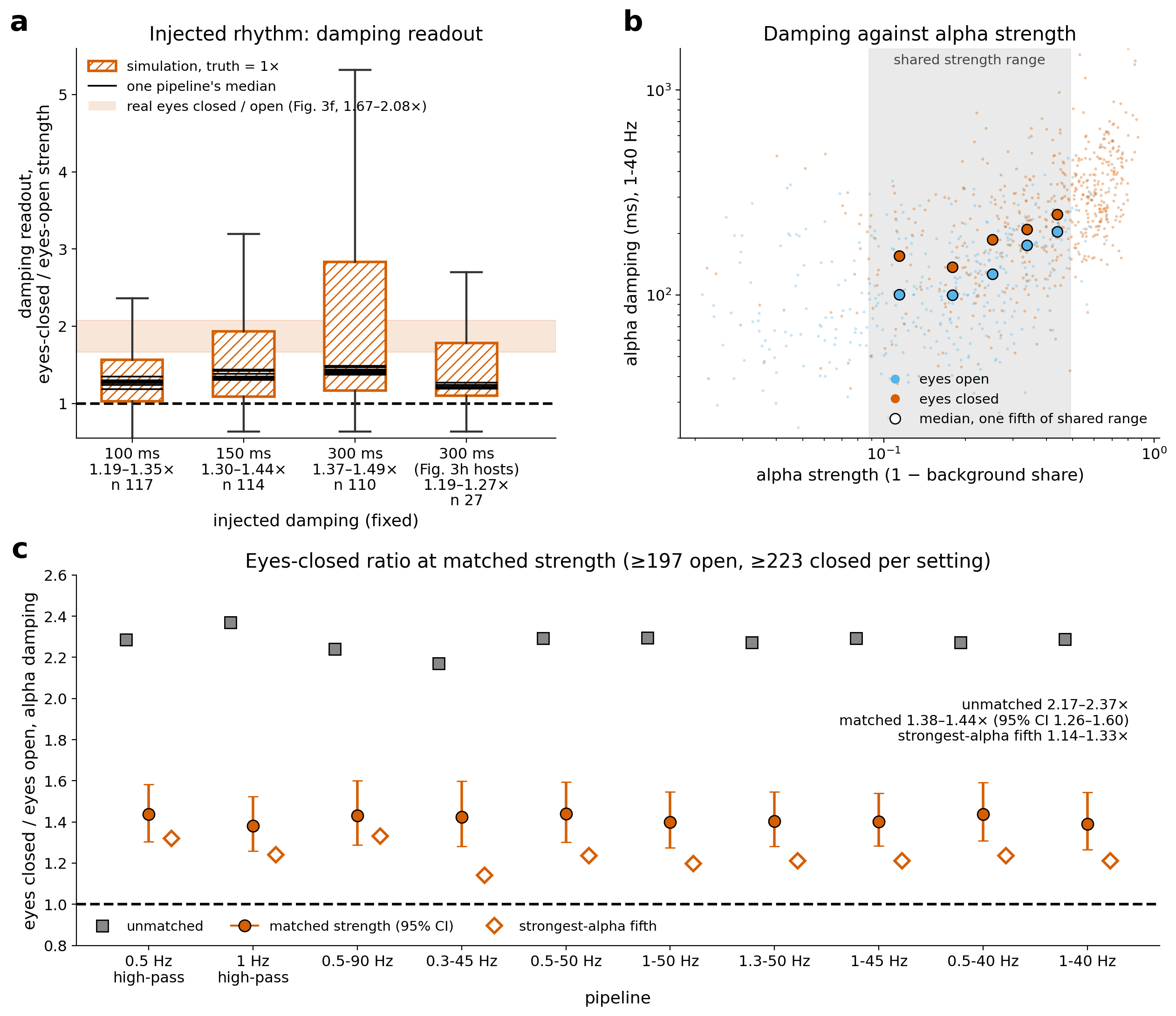

**Supplementary Fig. 11 | Alpha’s damping lengthens with the eyes closed beyond what its strength explains.**

***(a)*** *Strength alone: a 10-Hz rhythm of fixed damping (100, 150 or 300 ms) is added to the posterior channels of every eyes-open recording with alpha weaker than the cohort median, and the damping readout at eyes-closed strength is divided by that at eyes-open strength, so the truth is 1× (hatched boxes; horizontal lines, one pipeline’s median each; n, recordings kept). The rightmost group is the injection of Fig. 3h in its 27–40 host recordings. Strength alone lengthens the readout 1.19–1.49×, below the real eyes-closed ratio (shaded, 1.67–2.08×).* ***(b)*** *Real recordings at 1–40 Hz: alpha damping against alpha strength (one minus the background share), eyes open (blue) and eyes closed (orange), with the medians of five equal-count bins over the strength range both states share (grey). At the same strength, eyes-closed damping is longer.* ***(c)*** *The eyes-closed to eyes-open ratio of alpha damping per pipeline: unmatched (grey squares, 2.17–2.37×; pooled over recordings on the posterior channels, hence above the per-subject 1.67–2.08× of Fig. 3f), at matched strength from a regression of log damping on state and a cubic in log strength within the shared range (orange circles, 1.38–1.44×, with 95% intervals from 1,000 subject-clustered bootstrap resamples) and in the strongest-alpha fifth (open diamonds, 1.14–1.33×). At least 197 eyes-open and 223 eyes-closed recordings enter each setting.*

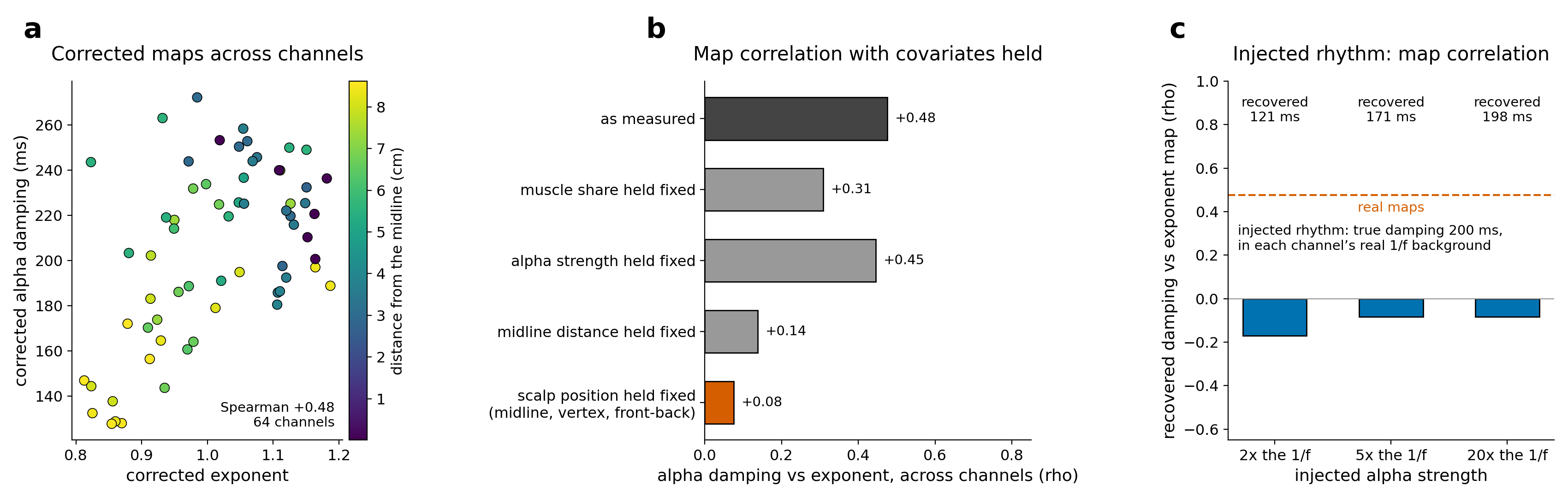

**Supplementary Fig. 12 | The two corrected EEG maps share scalp position, not a readout.**

***(a)*** *The corrected alpha damping and exponent maps across the 64 channels (Spearman +0.48), colored by each channel’s distance from the midline.* ***(b)*** *The same correlation with covariates held fixed by partial Spearman correlation: the muscle share (power at 70–240 Hz), alpha strength, midline distance, and scalp position (midline distance, distance from the vertex and front–back position). Position alone takes the correlation to +0.08, so the two maps resemble each other through where the channels sit, not through the readouts.* ***(c)*** *A rhythm of fixed 200-ms damping injected into each channel’s real 1/f background at 2, 5 and 20 times the 1/f power. The recovered damping (121–198 ms) does not follow the exponent map (ρ −0.17 to −0.08, bars) where the real maps correlate at +0.48 (dashed), so the exponent map does not leak into the damping readout.*

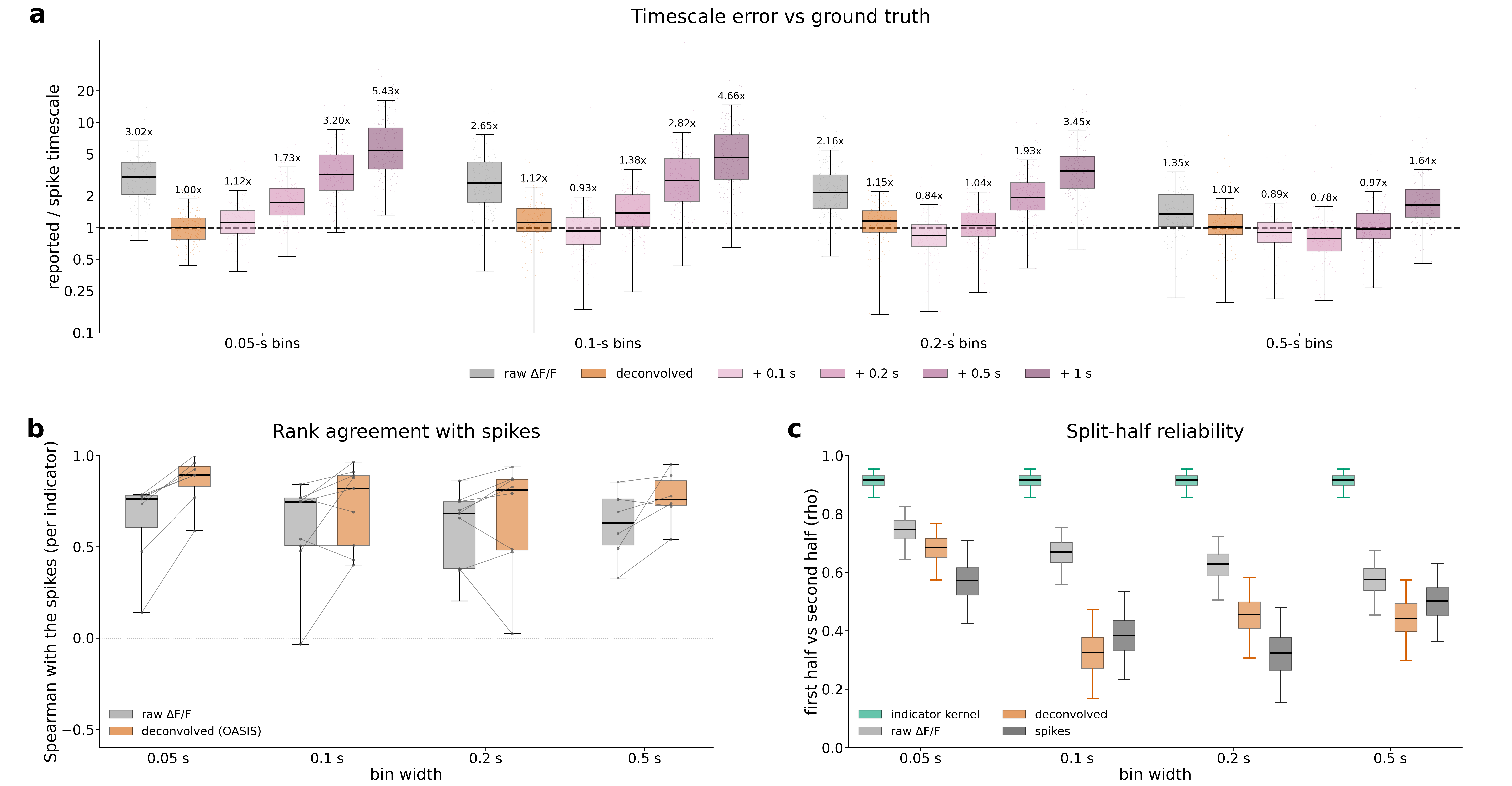

**Supplementary Fig. 13 | Figure 4d–f at every bin width.**

*Figure 4d–f repeated at bin widths of 0.05, 0.1, 0.2 and 0.5 s (the main text uses 0.05 s).* ***(a)*** *Reported over spike timescale per neuron for raw ΔF/F, deconvolved events and events smoothed with Gaussians of 0.1–1 s; boxes are medians and quartiles, whiskers 1.5 interquartile ranges, dots neurons, and the median ratio is printed above each box. Deconvolved events match the spikes at every width (1.00–1.15×); raw ΔF/F overestimates less as the bin widens (3.02× to 1.35×), because a wider bin absorbs more of the indicator’s transient; smoothing of 1 s lengthens the readout at every width, and the error grows with the smoothing width at the finer bins.* ***(b)*** *Spearman correlation with the spike timescales within each indicator (dots, one per indicator; lines join the same indicator) for raw ΔF/F and deconvolved events.* ***(c)*** *Split-half reliability across neurons (first against second half of each recording; bootstrap 95% intervals) of the indicator kernel, raw ΔF/F, deconvolved events and the spikes themselves. The kernel’s reliability does not depend on the bin, and at every width it exceeds the spikes’ own.*

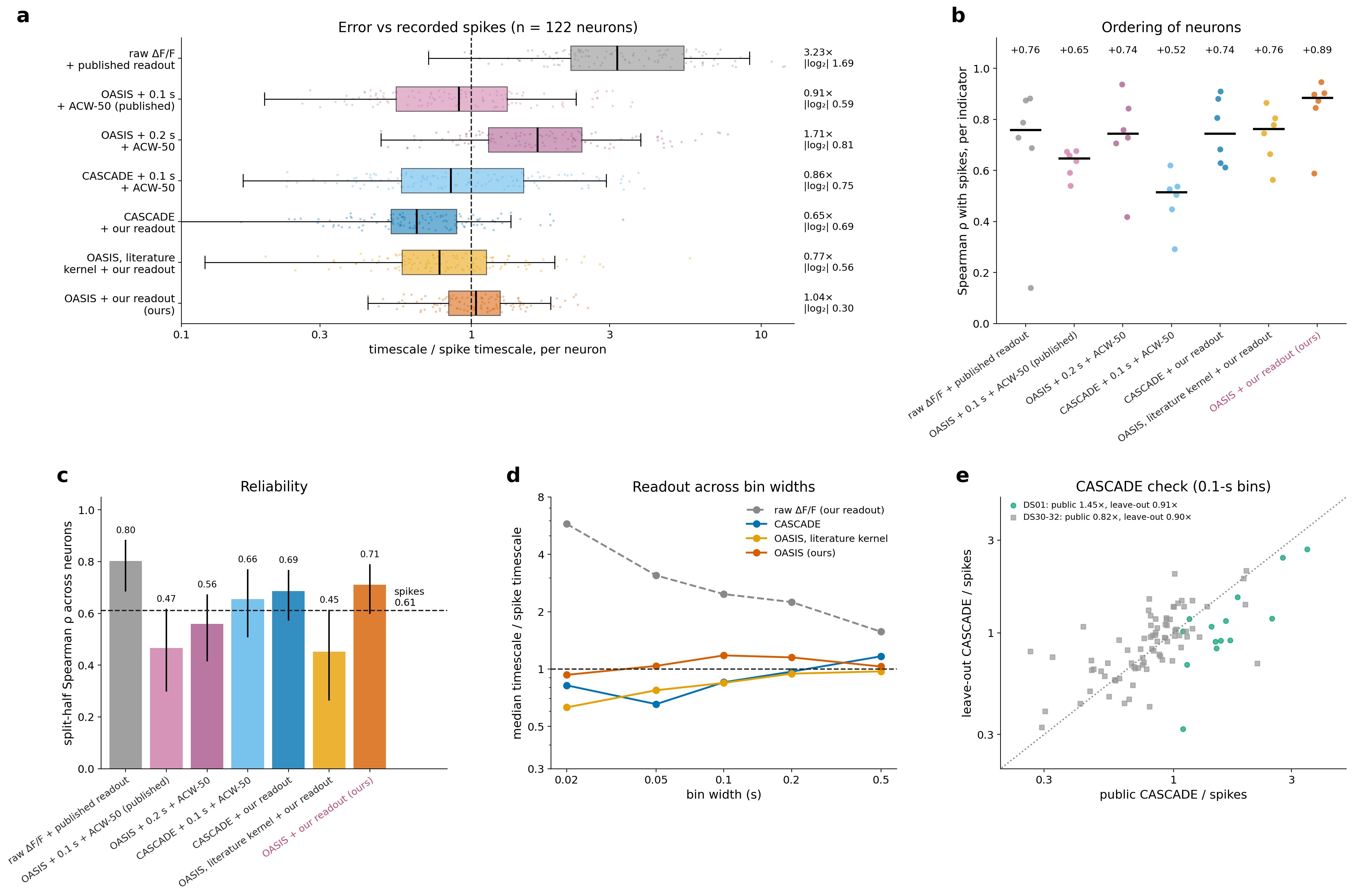

**Supplementary Fig. 14 | The calcium readout against the field’s remedies.**

*Our readout (OASIS deconvolution, unsmoothed events read with Eq. 11 at 50-ms bins; orange) against the field’s remedies on the 122 neurons of the GCaMP6 and jGCaMP7/8 sets that every pipeline could read (Methods): raw ΔF/F with the published readout (ACW-50, divided by ln 2 here to give its equivalent decay time); OASIS events smoothed with 0.1 or 0.2 s, then the same readout; CASCADE spike probabilities, from models retrained with the scored neurons held out, read with the published protocol and with our readout; and OASIS with a fixed literature kernel per indicator and our readout.* ***(a)*** *Timescale over spike timescale per neuron (boxes: median and quartiles; dots: neurons), with the median ratio and the median absolute log₂ error at right. Ours lands at 1.04× with the smallest spread (0.30).* ***(b)*** *Ordering of neurons within each indicator, as the Spearman correlation with the spike timescales (dots, one per indicator; bars, medians).* ***(c)*** *Split-half reliability across neurons with 95% bootstrap intervals, against the spikes’ own (dashed, 0.61).* ***(d)*** *The median ratio of our readout across bin widths by deconvolution method, with raw ΔF/F read the same way for comparison.* ***(e)*** *The CASCADE check: per-neuron ratios from the public ensembles against those from the models retrained with the neuron held out, at 0.1-s bins, for OGB-1 (DS01) and the jGCaMP8 sets (DS30–32). The retrained models read 0.91× on OGB-1 and 0.90× on jGCaMP8, where the public ensembles read 1.45× and 0.82×.*

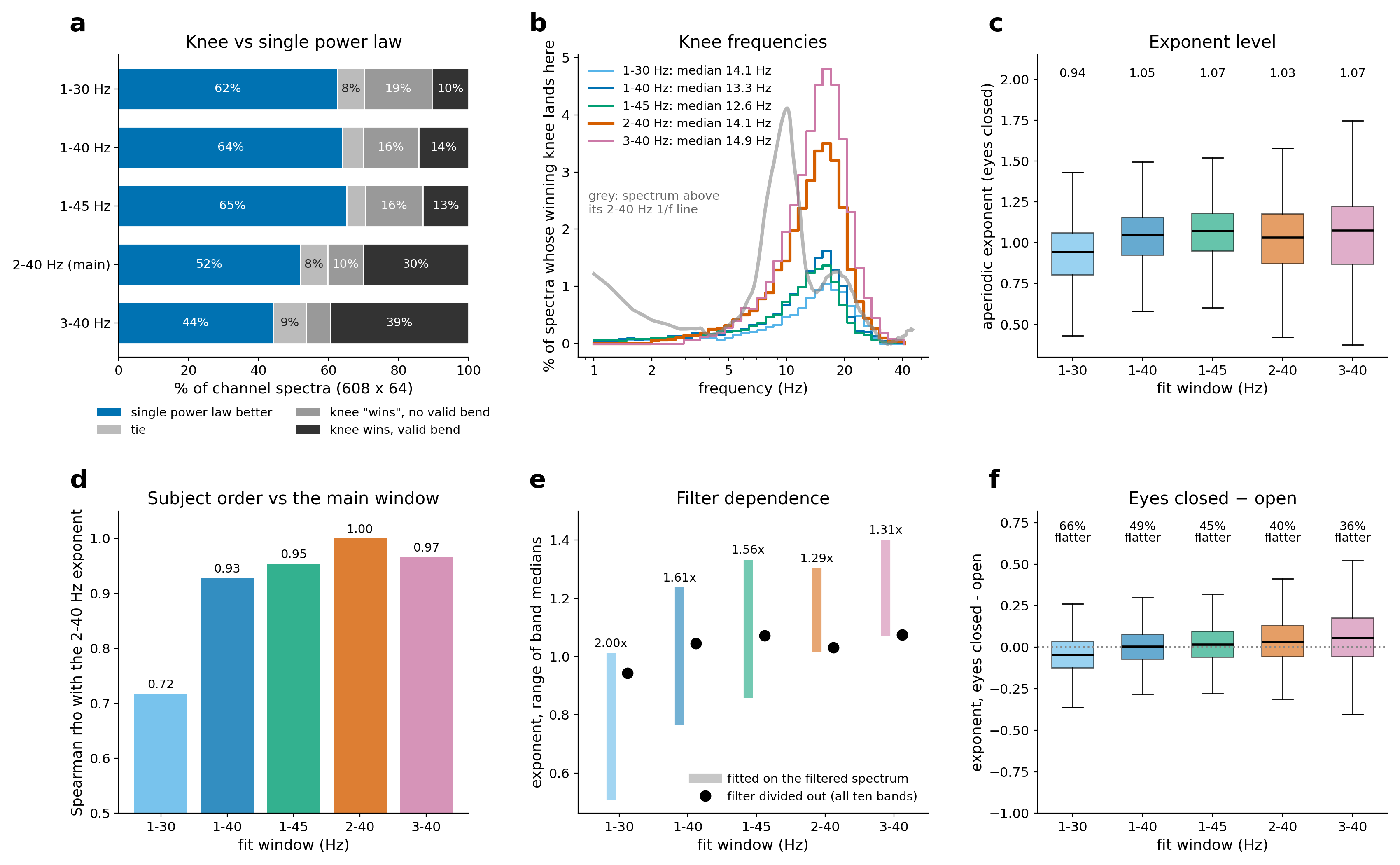

**Supplementary Fig. 15 | The 1/f fit window does not change the EEG conclusions.**

*The main text fits the 1/f over 2–40 Hz; four other windows from the resting-EEG literature (1–30, 1–40, 1–45 and 3–40 Hz) are compared, eyes closed, all 608 subjects.* ***(a)*** *The verdict between a single power law and a knee per window (knee better when its BIC is lower by more than 10; valid only if its bend lies inside the window), as a share of the 608 × 64 channel spectra.* ***(b)*** *Where the winning knees land, as a share of spectra per frequency bin, with the cohort spectrum above its 2–40 Hz 1/f line in grey: under every window the knees pile up between the alpha and beta peaks (medians 12.6–14.9 Hz).* ***(c)*** *The exponent per window (median and quartiles across subjects).* ***(d)*** *Spearman correlation between each window’s subject exponents and the 2–40 Hz ones: the windows order subjects alike (0.93–1.00) except 1–30 Hz (0.72).* ***(e)*** *The exponent under the ten published filters per window: the range of band medians fitted on the filtered spectrum (bars, 1.29–2.00×) against the one value every band returns once the filter is divided out (dots).* ***(f)*** *Eyes closed minus eyes open per window, with the share of subjects whose exponent is flatter with eyes closed.*

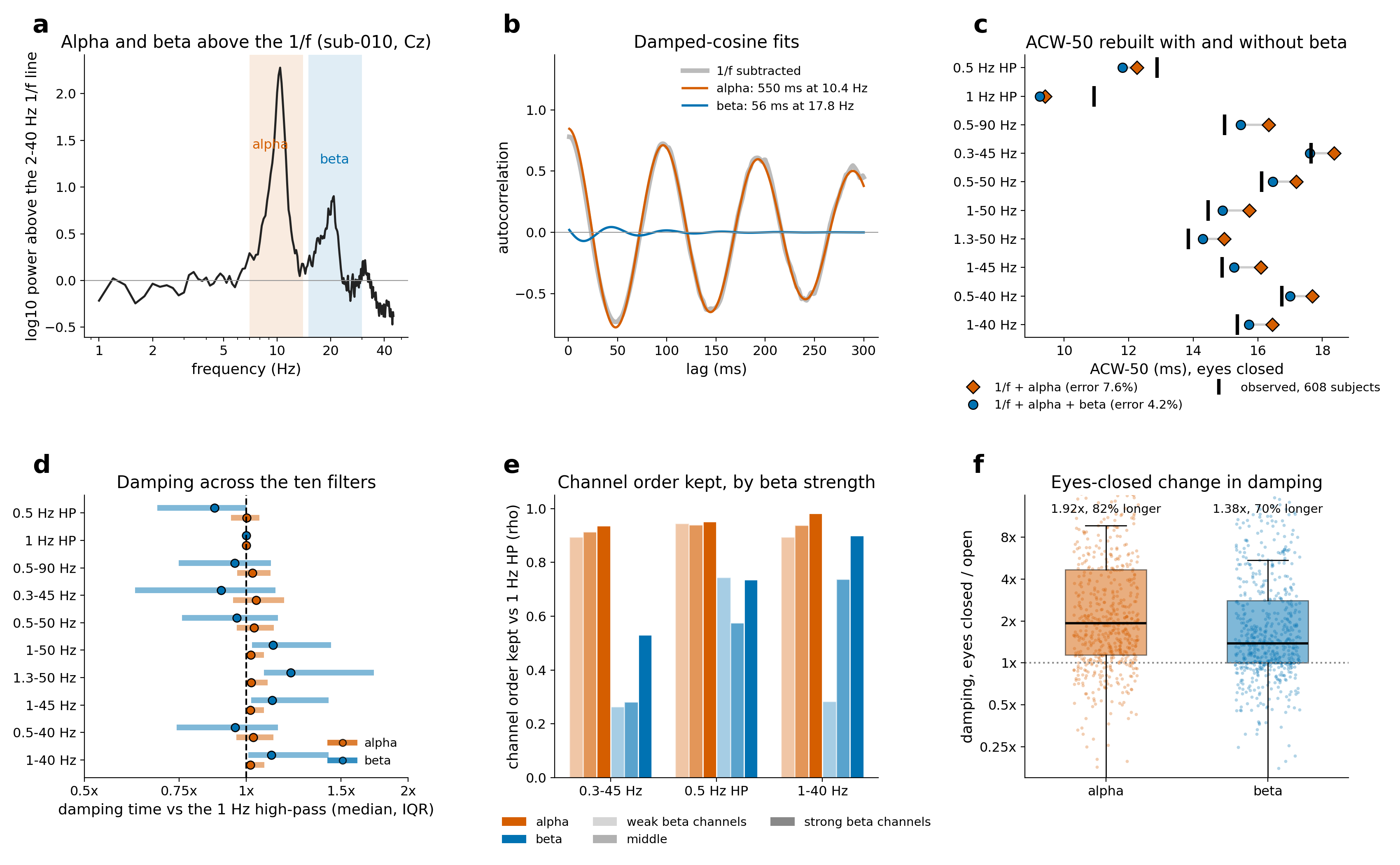

**Supplementary Fig. 16 | Beta as a second rhythm.**

***(a)*** *One channel’s spectrum above its 2–40 Hz 1/f line (sub-010, Cz), with the alpha (7–14 Hz) and beta (15–30 Hz) bands shaded.* ***(b)*** *Its autocorrelation with the fitted 1/f subtracted (grey) and the two damped cosines fitted to it: alpha at 10.4 Hz with 550 ms damping and beta at 17.8 Hz with 56 ms.* ***(c)*** *ACW-50 rebuilt from the cohort spectrum as 1/f plus alpha (diamonds) and as 1/f plus alpha plus beta (circles) under each setting, against the observed value (bars, 608 subjects). Adding beta lowers the mean error from 7.6% to 4.2%.* ***(d)*** *Each rhythm’s damping time under the ten filters relative to the 1 Hz high-pass (median and interquartile range across subjects): alpha’s median stays within a few percent of 1× under every filter, whereas beta’s moves between about 0.85× and 1.2× with a wide spread, because the filters cut into its band.* ***(e)*** *Whether a filter keeps the order of channels for each rhythm, as the Spearman correlation of channel values with those under the 1 Hz high-pass (first 250 subjects, three settings shown), for the channels with weak, middle and strong beta (thirds of beta strength). Alpha’s order is kept everywhere; beta’s is kept less well and best where beta is strong, because a weak rhythm cannot be measured against the 1/f.* ***(f)*** *Eyes closed against open: alpha’s damping lengthens 1.92× (82% of subjects longer) and beta’s 1.38× (70%).*
